# EEG temporal persistence and avalanche statistics during meditation: an exploratory sham-controlled photobiomodulation crossover study

**DOI:** 10.64898/2026.12.09.772765

**Authors:** Marzieh Zare, Sorenza P. Bastiaens, Soroush Ziaee, Zheng Wang, Shirin Taghian, Genane Loheswaran, Lew Lim, Reza Zomorrodi

**Author notes:** Correspondence: Marzieh Zare; Reza Zomorrodi.

## Abstract

**Background:** Studies of photobiomodulation (PBM) and EEG have mostly measured oscillatory power, which shows how amplitude is spread across frequencies but not how large events are ordered and grouped in time. We asked whether PBM during meditation changes this temporal organization.

**Methods:** In a randomized, double-blind, sham-controlled crossover experiment, 19 experienced meditators received 810-nm stimulation pulsed at 4, 10, 40 or 120 Hz, or sham. We pooled negative EEG peaks across channels and analyzed the same events at two levels that accounts of near-critical dynamics link: the ordering of inter-event intervals, quantified by the Hurst exponent from detrended fluctuation analysis, and the grouping of events into neuronal avalanches.

**Results:** Event timing was temporally persistent (median Hurst exponent 0.669 at a detection threshold of 2.75 SD, against 0.510 after interval permutation), and persistence rose across the stimulation period. It rose under sham as well, and active and sham sessions did not differ after correction. The fitted avalanche size exponent rose in the same way. Avalanche sizes and durations were not scale-free: power laws were rejected in over 90% of windows, and the spatial and scaling controls showed that much of the clustering came from neighboring electrodes. In exploratory analyses, mystical-experience scores were associated with persistence at 40 Hz during later stimulation (*ρ* = 0.481–0.484, *q* = 0.144, not surviving correction) and with its late-to-post change at 120 Hz (*ρ* = 0.642, *q* = 0.025). Neither association held across detection thresholds.

**Conclusions:** The timing of EEG events becomes more temporally structured over a meditation session, without scale-free cascades, and pulsed PBM added no change we could resolve beyond that shared trajectory. One dynamical account, testable in future work, is that meditation sets the operating point of the network and that homeostatic regulation within a broad near-critical regime absorbs the small additional perturbation from pulsed light.

## 1. Introduction

Photobiomodulation (PBM) uses light to influence biological activity. In healthy adults, transcranial 1064-nm stimulation has increased optically estimated oxidized cytochrome-c-oxidase and oxygenated hemoglobin relative to placebo, providing a physiological rationale for investigating its effects on brain activity (Wang et al., 2017). Human EEG studies have reported changes in oscillatory power with continuous-wave 1064-nm stimulation and pulsed transcranial–intranasal 810-nm stimulation (Wang et al., 2019; Zomorrodi et al., 2019). These observations motivate a complementary question: does PBM also alter the temporal organization of collective EEG events?

Meditation provides a setting in which ongoing neural dynamics may matter for the response to stimulation. Experienced practitioners have shown enhanced gamma activity and synchrony during compassion practice (Lutz et al., 2004), whereas focused-attention meditation has been associated with reduced long-range temporal correlations in oscillation amplitudes relative to eyes-closed rest (Irrmischer et al., 2018). Spectral changes during breath-focused meditation also differ between experienced practitioners and novices, particularly in the aperiodic component (Rodriguez-Larios et al., 2021). These findings concern different practices and measurements; they do not define a single electrophysiological signature of meditation. They nevertheless motivate examining temporal organization alongside spectral power.

Spectral power describes how EEG amplitude is distributed across frequencies. It does not describe when large events occur relative to one another. We examine this temporal organization at two levels, using the same events. The first level is their order: the Hurst exponent estimated from ordered inter-event intervals measures whether long and short gaps between events persist across many successive intervals. The second level is their grouping: avalanche analysis collects events separated by short gaps into clusters and characterizes cluster size and duration. The duration exponent describes the distribution of cluster lifetimes, not long-range memory in their sequence, so the two levels answer different questions. Both descriptions are obtained at a cost in spatial specificity: simultaneous crossings are merged and electrode identity is discarded before intervals or clusters are built, so no event-based result reported here localizes a change to a region or a source. The companion source-resolved spectral analysis is the spatially specific counterpart to these measures, and the spatial controls in Section 2.7 bound how much of the pooled structure reflects field spread rather than spatially distinct activity.

The reason to study both levels together comes from the criticality framework. Neuronal avalanches were first described as cascades of spontaneous local-field-potential activity in rat cortical cultures and acute slices (Beggs and Plenz, 2003), and avalanche-like organization has since been reported in human resting-state MEG (Shriki et al., 2013). Long-range temporal correlations, a second signature associated with near-critical dynamics, have been described in the amplitude fluctuations of human oscillations (Linkenkaer-Hansen et al., 2001). The two signatures can be linked. In a network model, scale-free avalanches and long-range temporal correlations in oscillations emerged jointly when excitation and inhibition were balanced (Poil et al., 2012). In source-reconstructed MEG and EEG, individual differences in the scaling exponents of long-range temporal correlations were strongly correlated with those of avalanche size and lifetime distributions, and the correlation between avalanche exponents and behavioral scaling was accounted for by the temporal correlations (Palva et al., 2013). Experimental work in cortical slice cultures also linked avalanche-supporting conditions to a broad stimulus-response dynamic range (Shew et al., 2009). Measuring both from one event train therefore asks whether temporal persistence is accompanied by scale-free cascades in these recordings, without assuming that findings from models, cultures, source-reconstructed signals or oscillation-amplitude envelopes transfer to event-based measures of pooled scalp EEG.

Here, negative peaks are pooled across electrodes and grouped by the interval between successive peaks, an implementation previously applied to scalp EEG (Jannesari et al., 2020). Spatial averaging and overlapping measurement fields complicate the interpretation: sampling and threshold choices can alter inferred avalanche distributions without changes in the underlying dynamics (Pinheiro Neto et al., 2022). Critical scaling therefore requires convergent evidence from distributional, exponent-relation and shape analyses (Friedman et al., 2012), including goodness-of-fit tests and comparison with alternative models (Clauset et al., 2009).

The companion study analyzes source-resolved spectral power, alpha peak-frequency dynamics and subjective experience in the same PBM–meditation experiment (Bastiaens et al., under review at NeuroImage). It asks where and at which frequencies EEG amplitude changes; the present study asks how the timing and clustering of threshold crossings change. For both levels we examine session trajectories and sham-controlled changes, and for interval persistence we also examine associations with reported meditation experience. Distributional and surrogate analyses assess whether the avalanche measures support a critical-scaling interpretation. These analyses are exploratory; changes within an active session alone cannot establish a stimulation effect.

Our question is whether pulsed PBM changes the temporal organization of collective EEG events beyond the change produced by the meditation session itself. We tested two directional hypotheses. First, if PBM shifts collective dynamics toward a more correlated regime, baseline-adjusted interval persistence should increase more under active stimulation than under sham. Second, if that shift reflects a change in cascade organization and not in amplitude alone, the avalanche size and duration exponents and the measured size–duration slope should move toward the mean-field relation. The data gave a different picture. Persistence and the size exponent rose across the session under sham as well as under active stimulation, and the distributional and scaling checks pointed away from scale-free organization. The design also leaves one comparison open by construction. Every session involved meditation, and the PRE segment is a pre-practice rest baseline that always precedes practice, so it is confounded with position in the session and cannot serve as an independent rest arm. Separating a meditation effect from a stimulation effect needs a non-meditation arm, which this experiment does not contain.

## 2. Materials and methods

### 2.1. Participants and protocol

Twenty experienced meditators were enrolled in a randomized, double-blind, sham-controlled crossover experiment. Participants received 810-nm PBM at 4, 10, 40 or 120 Hz, or sham stimulation, in separate sessions with a one-week washout interval (Bastiaens et al., under review at NeuroImage). One participant withdrew before completing the full crossover protocol and was excluded, leaving a retained cohort of 19 participants (10 female, 9 male) aged 30 to 64 years. Within the retained cohort the unit of missingness is a participant-condition recording rather than a participant, so sample size varies by condition.

Each session comprised approximately 5 min of eyes-closed rest (PRE), 20 min of focused-attention meditation during active or sham stimulation (DURING), and 5 min of eyes-closed rest (POST). The DURING-to-POST transition therefore combined stimulation cessation with a change from meditation to rest. An additional no-device meditation condition was incomplete across participants and was excluded.

Following each session, participants completed the 30-item Mystical Experience Questionnaire (MEQ), which assesses reported mystical-type experience (Barrett et al., 2015). MEQ total scores, summing to a maximum of 150, were used in the association analyses of Section 2.9. The questionnaire refers to the session as a whole, so it cannot be resolved into separate PRE, DURING and POST scores.

The study protocol was approved by the Advarra Institutional Review Board (protocol Pro00065969) and all participants provided written informed consent on the IRB-approved form before participation. Eligibility required regular meditation practice and a minimum of 1,500 hours of cumulative meditation experience.

### 2.2. Device, acquisition and preprocessing

The Vielight Neuro Pro delivered 810-nm light through six cortical emitters positioned at Fpz, F3, F4, CPz, TP7 and TP8, together with a cerebellar and an intranasal emitter. Each transcranial and cerebellar LED delivered a set irradiance of 100 mW/cm², whereas the intranasal LED delivered 50 mW/cm². Active sessions used pulse frequencies of 4, 10, 40 or 120 Hz, and during sham stimulation the LEDs remained off. All emitters were pulsed with a fixed 50% duty cycle at every pulse frequency, so that pulse width scaled inversely with frequency (125.0, 50.0, 12.5 and 4.2 ms at 4, 10, 40 and 120 Hz respectively) while set irradiance, time-averaged irradiance, radiant exposure and total delivered optical energy were identical across the four active conditions. Pulse frequency was therefore the only optical parameter that differed among active conditions. The set irradiances correspond to time-averaged irradiances of 50 mW/cm² at the transcranial and cerebellar emitters and 25 mW/cm² intranasally, and to radiant exposures of 60 J/cm² and 30 J/cm² over the 20-min stimulation period.

Continuous EEG was recorded using a 64-channel SynAmps RT2 system and a Quik-Cap Neo Net with Ag/AgCl electrodes in the extended 10-20 montage. AFz served as ground and the recording reference was between Cz and CPz. Acquisition used a sampling rate of 1 kHz and an online bandpass of 0.1-250 Hz.

EEG was supplied after preprocessing with RELAX (Bailey et al., 2023) in EEGLAB (Delorme and Makeig, 2004), which assigned BESA 10-5 electrode locations, removed CB1, CB2, F11, F12, FT11 and FT12, resampled to 500 Hz, applied an acausal 0.5-80-Hz Butterworth bandpass and a 60-Hz notch, and attenuated artifacts using targeted wavelet-enhanced independent component analysis with the Picard algorithm (Ablin et al., 2018). Quality inspection of the spectra showed a narrow, sharp 40-Hz peak in recordings from the 40-Hz PBM condition, consistent with contamination at the stimulation pulsation frequency, which would otherwise be detected as events. After standard RELAX preprocessing, all 40-Hz recordings were therefore cleaned with Zapline-plus (Klug and Kloosterman, 2022), with the target noise frequency set to 40 Hz. This was preferred to a conventional notch filter because it selectively attenuates the narrowband stimulation-frequency artifact while minimizing distortion of neighboring spectral activity. All 40-Hz results are computed on these cleaned recordings; sham and the other conditions used the standard RELAX-cleaned recordings. The 4-Hz and 10-Hz stimulation frequencies also fall inside the analyzed band and were not removed; 120 Hz lies outside it. These procedures were performed upstream of the present broadband event analysis, which required 500-Hz inputs and applied no further resampling or filtering.

### 2.3. Montage, referencing and event detection

Recordings carried 45–56 channels after preprocessing, with a median of 54. We therefore used a fixed 54-channel montage, reconstructing missing channels by spherical-spline interpolation (Perrin et al., 1989). This matched the companion study’s channel handling and retained the cohort. Interpolation was chosen for statistical power rather than on measurement grounds, and it carries two costs. It cannot add spatial specificity, because electrode identity is discarded when events are pooled, and a reconstructed channel is a weighted sum of its neighbors, so simultaneous crossings on adjacent electrodes are partly duplicated. The second cost is bounded by the spatial controls in Section 2.7. As a sensitivity check, the interval-based Hurst analysis was repeated on a fixed 25-channel montage without interpolation, excluding recordings that lacked any of those channels (Supplementary Section S1.1). Each recording was re-referenced to the whole-head average before restriction to the analysis montage. Each channel was then standardized using the mean and standard deviation of that session’s PRE recording. This maintained a fixed physical amplitude threshold across PRE, DURING and POST, rather than redefining the threshold within each phase.

Events were one peak per suprathreshold negative excursion: every continuous run of samples at or below threshold contributed one event at its minimum. Events were pooled across channels in time order, and detection did not cross preprocessing cuts. Negative excursions follow the convention this event definition carries from local-field-potential recordings, although scalp polarity depends on source orientation and electrode position. Sensitivity to the choice of polarity was not tested.

To match the reference event definition reported by Jannesari et al. (2020), results are shown at 2.75 baseline SD. This threshold was adopted for cross-study comparability rather than selected from the present data. Avalanche analyses therefore covered the full 2.00–4.00 SD grid in steps of 0.25, and the Hurst exponent and questionnaire associations were recomputed at five additional thresholds: 2.00, 2.50, 3.00, 3.50 and 4.00 SD.

### 2.4. Analysis windows

EEG was analyzed in non-overlapping five-minute windows: one each for PRE and POST, and four for DURING (Dur5, Dur10, Dur15 and Dur20). Windows with less than 120 s of data were excluded, as in the companion study (Bastiaens et al., under review at NeuroImage). Windows were defined on the data retained after artifact removal, so their boundaries are approximate in clock time and Dur20 is often slightly shorter than the others. The session trend holds when the number of intervals is kept constant across windows (Supplementary Section S1.1).

### 2.5. Long-range temporal correlations

Long-range temporal correlations were estimated by detrended fluctuation analysis (DFA) of the inter-event-interval series, following the event definition used by Jannesari et al. (2020). Within each window, pooled events were ordered in time and events at the same sample were merged. If *t*_1_ < ⋯ < *t_M_* are the resulting distinct event times, the DFA input was the ordered sequence of *n* = *M* − 1 intervals

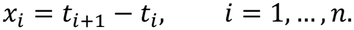

No avalanche separation time was used in this calculation. After events at exactly the same sample were merged, every successive interval entered the sequence regardless of its length; the 24 ms clustering rules described in Section 2.7 applies only to the avalanche analysis.

Thus, although the event train is a point process rather than a regularly sampled signal, its successive intervals form a discrete sequence indexed by event order. Intervals were calculated on the retained sample sequence, including joins between preprocessing segments; intervals spanning those joins were not separately excluded.

This measure describes the temporal ordering of threshold crossings. It differs from DFA of band-limited oscillation-amplitude envelopes, the established EEG measure of long-range temporal correlations (Linkenkaer-Hansen et al., 2001; Hardstone et al., 2012). Interval-based scaling belongs to the point-process tradition (Teich et al., 1997; Lowen and Teich, 2005). Here, analyzing intervals and avalanches from the same events permits a comparison of two distinct signatures: persistent ordering of intervals and scale-free distributions of cluster sizes. Neither entails the other.

DFA followed Kantelhardt et al. (2002). After subtracting the mean interval, the sequence was integrated to the profile

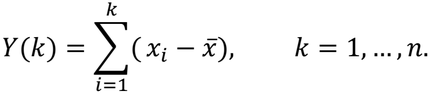

At each scale *s*, measured in consecutive intervals, *Y*(*k*) was divided into *N_s_* = ⌊*n*/*s*⌋ non-overlapping segments. A first-order polynomial *Ŷ*_*ν*,*s*_(*j*) was fitted within each segment *ν* and removed. The fluctuation at that scale was

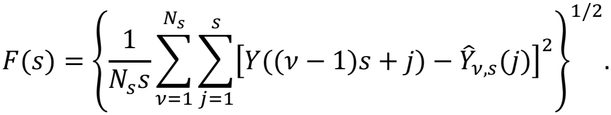

The Hurst exponent ℎ was the slope in log_10_*F*(*s*) = ℎlog_10_*s* + *c*. Twenty logarithmically spaced candidate scales were generated from four intervals to one quarter of the series length, rounded to distinct integer values; each retained scale therefore contained at least four segments. Fit *R*^2^ and the fitted range log_10_(*s*_max_/*s*_min_) were recorded. Windows required at least 100 intervals. Because *s* counts intervals rather than seconds, segments at the same *s* can span different amounts of elapsed time; ℎ characterizes persistence in interval ordering rather than scaling of the continuous EEG waveform.

For a reference control, each interval series was randomly permuted ten times and the median shuffled exponent was retained; this is the per-window control shown in Figure 2B. The control was additionally recomputed with 200 permutations per series, which leaves the median unchanged and supports the percentile and exceedance statistics in Section 3.1.1. Permutation preserves the interval distribution while destroying its ordering. An original exponent above 0.5 that approaches 0.5 after shuffling therefore supports temporal persistence in that ordering. Robustness checks refitted each series with quadratic and cubic detrending, compared mean intervals between the two halves of each series, and applied augmented Dickey-Fuller and KPSS tests (Dickey and Fuller, 1981; Kwiatkowski et al., 1992). Both stationarity tests included a constant, with lags selected by the Akaike information criterion (AIC) for the augmented Dickey-Fuller test and automatic lag selection for KPSS (statsmodels 0.14.6).

### 2.6. Band-resolved Hurst analysis

Band decomposition was applied only to the interval-based Hurst analysis and its MEQ associations. We examined whether those associations varied across frequency bands, including whether they were concentrated in bands containing the stimulation frequency as an indirect examination of a possible entrainment account. Recordings were band-pass filtered with a zero-phase FIR filter into delta (0.5–4 Hz), theta (4–8 Hz), alpha (8–13 Hz), beta (13–30 Hz), low gamma (30–48 Hz) and high gamma (48–70 Hz). Filtering followed average referencing and montage restriction and preceded standardization using the filtered PRE signal. The low-gamma band includes 40 Hz, whereas 120 Hz lies outside the analyzed range; these analyses did not directly test entrainment. The gamma boundary was placed at 48 Hz for two reasons: it keeps the 40-Hz stimulation frequency and its immediate sidebands well inside a single band, so low gamma is unambiguously the band containing the stimulation frequency, and it keeps the 60-Hz notch out of that band. The notch therefore falls inside high gamma, so high-gamma estimates are affected by it. The upper edge of 70 Hz lies below the 80-Hz preprocessing bandpass edge. These band-specific filter effects are a further reason not to compare exponent magnitudes across bands, which Section 3.1.5 declines to do.

Within each band, event trains used the same analysis windows, DFA, trajectory features and statistical procedures as the broadband Hurst analysis. Avalanche analyses were not repeated by band. Band-pass filtering changes threshold crossings, event counts and inter-event times, so a bandwise avalanche analysis would require recalibrating the separation time rather than applying the common 24-ms rule unchanged. Moreover, the broadband avalanche fits did not provide stable power-law exponents or convergent scaling evidence, so extending those fits across six bands was not pursued.

### 2.7. Avalanche organization and scaling analyses

#### Event clustering

Avalanches were constructed from the same events by the interval method: successive events separated by less than a separation time belonged to one avalanche. Size *S* was the number of events and duration *T* the interval between the first and last. Jannesari et al. (2020) reported invariance over 16–32 ms in infant EEG and used 24 ms for their principal fits. We retained 24 ms as a literature-derived reference for comparison, not an optimum estimated from these recordings. Model fits, surrogate comparisons and active-versus-sham contrasts use this reference unless stated otherwise. Sweeps tested fixed separation times of 8–256 ms and data-scaled values of 0.5–4 times each window’s mean inter-event interval.

Detection did not continue a suprathreshold run across a preprocessing boundary, so no event spans a cut, but clustering was applied to the concatenated retained series, so events separated by a removed segment can be assigned to the same avalanche. Clusters within one separation time of a cut or window edge were excluded in the sweeps only. Merges spanning a cut were evaluated and account for 0.006% of all merges at the reference separation time.

#### Descriptive measures

The measured size–duration slope, *γ*_meas_, was fitted independently by unweighted least squares. The notation ⟨*S*⟩(*T*) denotes the mean avalanche size among avalanches with duration *T*:

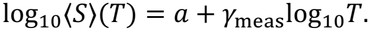

It was calculated at each occupied integer duration within the fitted duration support; at least three distinct durations were required. The regression weighted each occupied duration equally. Fit-quality diagnostics for this slope were not retained, so its measurement stability was not established here. These measures and mean avalanche size were examined descriptively across the session and in exploratory sham-controlled contrasts; estimation alone does not establish critical scaling.

#### Distribution fits and model comparison

Size and duration were fitted by maximum likelihood over finite discrete support; the fitted exponents are denoted *τ_S_* and *τ_T_*. Unlike procedures that select a lower cutoff to minimize the Kolmogorov–Smirnov distance (Clauset et al., 2009), the lower cutoff was fixed at two events for size and two samples (4 ms) for duration. Shorter and zero-duration clusters were excluded from duration fits. The upper cutoff was the largest value whose empirical probability reached 1%, following Jannesari et al. (2020). The resulting range in decades was recorded; one decade was a descriptive minimum for evaluating scaling, not a formal acceptance criterion.

Power-law, exponential and lognormal candidates were normalized over the same support within each window. Goodness of fit used the Kolmogorov–Smirnov distance and 1,000 simulated datasets per fitted model, with every dataset refitted and scored against its own fit. Models were rejected at *p* < 0.1 (Clauset et al., 2009). The small-sample correction to AIC (AICc) ranked candidates using their truncated likelihoods (Hurvich and Tsai, 1989); being best-ranked did not establish adequacy.

For the circular-shift control, each channel’s event times were shifted by an independently sampled offset and wrapped at the window boundaries before pooling and reclustering at 24 ms. This preserved event counts and each channel’s circular temporal pattern while disrupting cross-channel alignment, the rationale for independent circular shifts in earlier avalanche controls (Zhigalov et al., 2017; Capek et al., 2023). Surrogate distributions were fitted identically to observed distributions. Two further controls permuted within-channel intervals or redrew event times uniformly within the window, preserving channel event counts.

#### Scaling relations and shape

Under the scaling hypothesis,

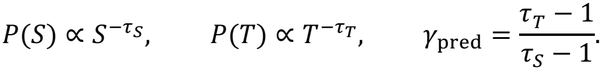

The predicted slope should agree with *γ*_meas_. Mean-field scaling predicts *τ_S_* = 3/2, *τ_T_* = 2 and *γ* = 2. When *τ_T_* ≤ 1 while *τ_S_* > 1, the predicted slope is nonpositive and cannot describe the expected increase of mean size with duration. Values of *τ_S_* near one make its denominator small and the prediction unstable.

For shape collapse, mean activity profiles are expected to follow *a*(*t*, *T*) = *T^γ^*^-1^*F*(*t*/*T*): profiles should overlap after time is divided by *T* and amplitude by *T^γ^*^-1^. The exponent is also written 1/(*σνz*) (Mehta et al., 2002; Friedman et al., 2012; Marshall et al., 2016). Avalanches lasting at least 20 ms were resampled to 20 normalized time points and averaged within six duration bins. A separate estimate, *γ*_shape_, minimized dispersion among these rescaled profiles. Under the scaling hypothesis it estimates the same exponent as *γ*_meas_, since integrating *a*(*t*, *T*) over *t* returns ⟨*S*⟩(*T*) ∝ *T^γ^*. Independent channel shifts provided a study-specific negative control; circular shifting is not part of the theoretical shape-collapse test.

#### Spatial controls

Coincident-event distances were compared with circular-shift surrogates, and simultaneous events within specified electrode distances were merged before clustering. Standard 10-5 electrode positions defined those distances. These checks assess spatial redundancy in sensor-level detections without uniquely separating neural interactions from field spread. Because a reconstructed channel is a weighted sum of its neighbors, interpolation contributes to coincidence at short electrode distances, and that contribution is part of what the merging radius removes. The same merging was applied to the interval series as a check on the persistence result, where it leaves the Hurst exponent essentially unchanged: the median exponent is 0.669 unmerged, 0.682 merging simultaneous events within 5 cm, 0.680 within 9 cm and 0.679 merging all simultaneous events, across a reduction in median interval count from 4,193 to 2,380. Persistence is therefore not carried by spatial redundancy, whether interpolated or anatomical.

### 2.8. Active-versus-sham contrasts

For each active frequency, baseline-adjusted participant-level contrasts were (active target − active PRE) − (sham target − sham PRE). The baseline adjustment removes between-arm offsets that are static within a session. Filtering of the 40-Hz recordings is described in Section 2.2. Targets were individual DURING windows and phase summaries; the DURING phase summary averaged its retained windows, and POST contributed one window. Only participants with all four required values contributed; nothing was imputed. Contrasts used two-sided exact sign-flip tests enumerating all sign assignments (Nichols and Holmes, 2002) and percentile 95% confidence intervals from 20,000 participant bootstrap resamples (Efron and Tibshirani, 1986). Holm correction controlled the familywise error rate at 0.05 (Holm, 1979), separately across the 16 frequency-by-DURING-window contrasts and the eight frequency-by-phase contrasts within each outcome. For the four avalanche outcomes, correction across all 64 window contrasts was also reported (Supplementary Section S2.3). Comparisons required at least eight complete participants; every eligible comparison had 15 or 16.

Within-stimulation slopes were fitted across Dur5–Dur20 for each participant-condition recording. For the condition-pooled trend, slopes were averaged across conditions within participant and tested against zero. Trends are reported for the Hurst exponent in Section 3.1.1 and for avalanche size and duration exponents in Section 3.2.2. To test stimulation specificity, each active-frequency slope was contrasted with the participant’s sham slope. Holm correction covered four frequency contrasts separately for Hurst and each avalanche outcome. Supplementary Sections S1.1 and S2.3 give additional trend and contrast estimates.

Contrasts that did not reach significance were additionally characterized by the effect sizes they exclude, because a contrast that is not detected is not thereby shown to be absent. A two-one-sided-test procedure declares equivalence against a symmetric margin when the 90% confidence interval for the contrast lies entirely inside that margin, so the smallest margin the data support is the larger absolute endpoint of that interval and requires no margin to be assumed. Those intervals where percentile bootstrap intervals over 20,000 participant resample, matching the method used for the contrasts themselves (Efron and Tibshirani, 1986). Margins are also expressed in units of the participant-level contrast SD, and a two-one-sided test against a reference margin of half that SD is reported, with each one-sided *p* value taken as the bootstrap proportion of resample means beyond its bound and the larger of the two retained. The half-SD reference was chosen as a conventional medium effect and was not prespecified, derived from a physiologically meaningful difference, or corrected for multiplicity, so these bounds describe precision and do not establish equivalence. They are reported for the eight frequency-by-phase Hurst contrasts (Supplementary Section S1.2) and for the 32 corresponding contrasts of the four avalanche measures (Supplementary Section S2.3).

### 2.9. Associations between temporal persistence and subjective experience

Associations with MEQ total score were restricted to the Hurst exponent. Avalanche–MEQ associations were not pursued because the fitted distribution exponents were sensitive to analysis settings and the measurement stability of the size–duration slope had not been established. The Hurst analysis used six trajectory features from the companion study (Bastiaens et al., under review at NeuroImage). Four measured change from PRE: Dur5, mean (Dur10_15_20), Dur20 and Post. The late-window mean required all three later DURING windows. Two measured transitions into rest: Post−Dur20 and Post−mean(Dur10_15_20), in which PRE cancels.

The six trajectory features were defined identically to those in the companion source-spectral analysis, permitting descriptive comparison of when associations occurred across the session. The underlying EEG measurements remained different: the companion features quantify source-level spectral power, whereas the present features quantify temporal ordering in pooled sensor-level event trains.

Within each condition, Pearson and Spearman correlations between MEQ total and each feature were computed with two-sided permutation *p* values from 10,000 permutations of the questionnaire scores, computed so that no *p* value is reported as zero (Phipson and Smyth, 2010), percentile 95% intervals from 10,000 paired participant bootstrap resamples, and Benjamini-Hochberg correction across the six features within each condition, separately for Pearson and Spearman correlations (Benjamini and Hochberg, 1995). The false discovery rate (FDR) was controlled at 0.05 within each such family; correction was also separate for each band or detection threshold and did not control the full exploratory search. The adjusted value is reported as *q*, and a cell meets the corrected threshold when *q* is below 0.05.

Condition specificity was described as the difference between the active and sham within-condition coupling slopes, expressed as MEQ points per standard deviation of the feature. That difference is descriptive; no interaction test was fitted, and the analysis does not establish that coupling differs from sham.

Figure 1 summarizes the study design and analysis pipeline.

**Figure 1.**
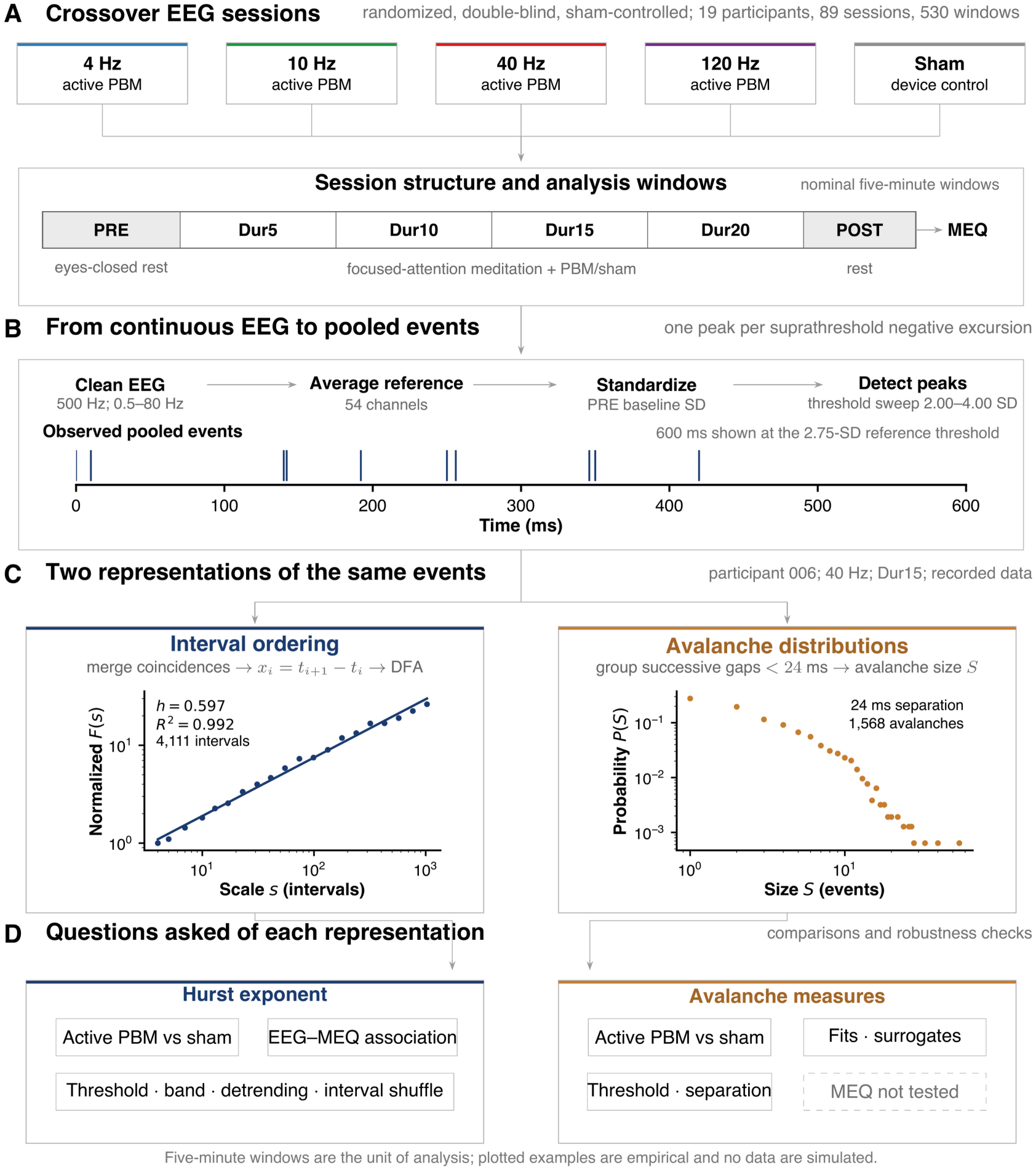
Study design and analysis pipeline. **A)** Crossover sessions at four active pulse frequencies and sham, each divided into PRE, four DURING windows and POST. **B)** Negative-peak detection and pooling across channels. **C)** The same events represented by interval ordering for DFA or by avalanche distributions after 24 ms clustering. **D)** Outputs of each representation and the tests applied to them. The Hurst exponent is compared between active stimulation and sham and related to MEQ total score, with threshold, band, detrending and interval-shuffle checks. Avalanche measures are compared between active stimulation and sham and assessed with distribution fits, surrogates and threshold and separation-time sweeps; they are not related to MEQ. Panels B and C use participant 006, 40 Hz, Dur15.

**Figure 2.**
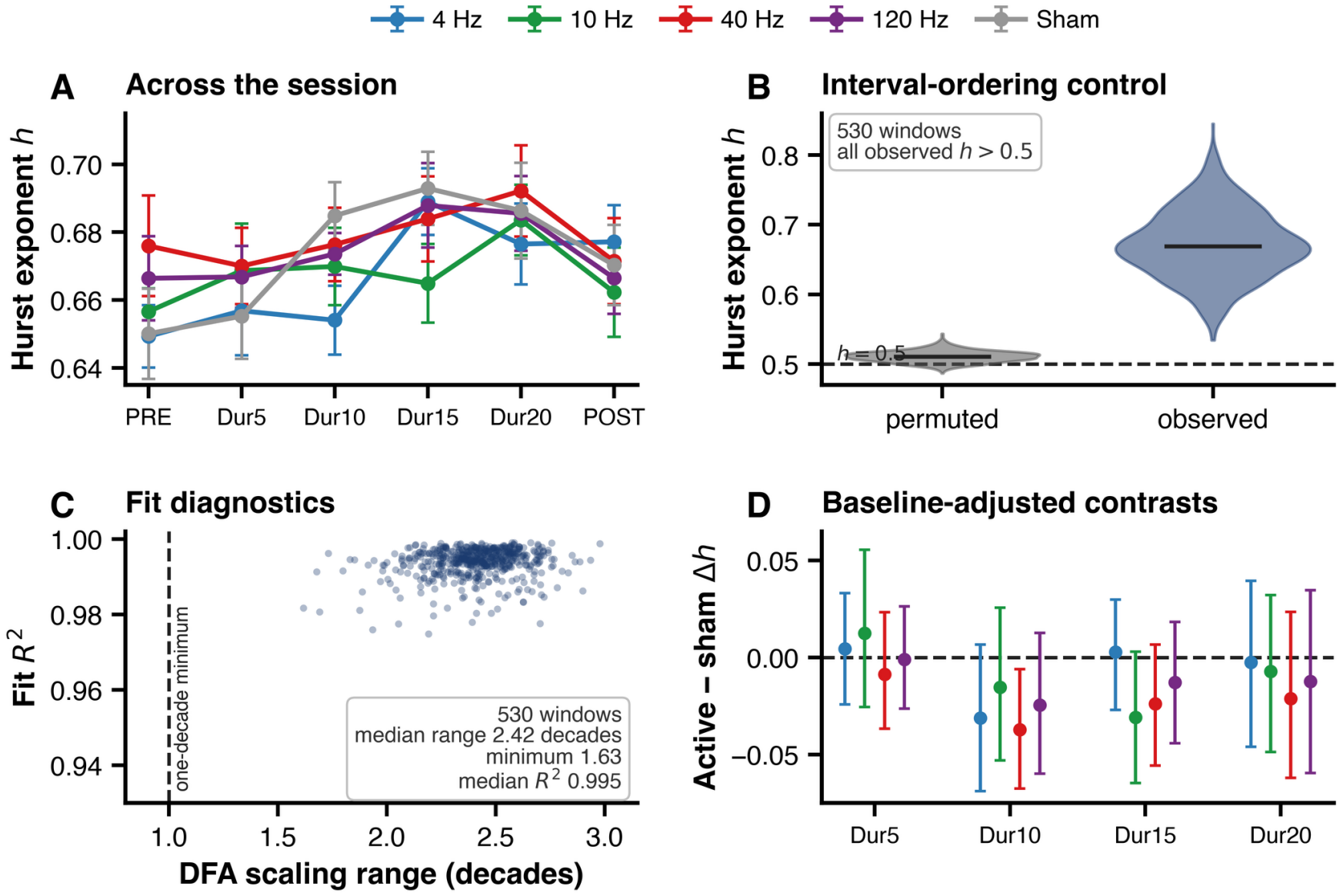
Long-range temporal correlations. **A)** Mean ℎ by condition and window. **B)** Observed and permuted ℎ. **C)** Scaling-range diagnostics. **D)** PRE-adjusted active-minus-sham contrasts.

## 3. Results

We first asked whether the order of inter-event intervals shows temporal persistence, how persistence changes across the session and relative to sham, and whether it is associated with reported meditation experience (Section 3.1). We then asked how the same events group into avalanches, whether avalanche size and duration support scale-free organization, and whether avalanche measures differ from sham (Section 3.2).

### 3.1. Long-range temporal correlations

#### 3.1.1. Event timing is persistent and strengthens across the session

Event timing was persistent throughout the recordings, and persistence rose over the stimulation period. At the literature-derived reference threshold of 2.75 SD, all 530 windows from 89 sessions in 19 participants yielded a Hurst exponent. The median was 0.669 (IQR 0.640–0.707), with a median scaling range of 2.42 decades and median fit *R*^2^ of 0.995. Every window had an exponent above 0.5 and above its shuffled control; the median shuffled exponent was 0.510 (Figure 2A, B, C). Recomputing the control with 200 permutations per series gave the same median. Across windows, the 2.5th and 97.5th percentiles of the permuted exponents were 0.470 and 0.553, and the largest permuted exponent anywhere was 0.650. Every window exceeded its own permuted median, and 517 of 530 (97.5%) exceeded all 200 of their permutations; the 13 exceptions were low-exponent windows, between 0.534 and 0.620, distributed across five participants.

Quadratic and cubic detrending gave similar estimates. The augmented Dickey–Fuller test rejected its unit-root null in all windows, but KPSS rejected level stationarity in 41.9%; persistence was robust to detrending order without establishing stationarity or isolating preprocessing-join effects (Supplementary Section S1.1).

The Hurst exponent increased across the stimulation period, with a small decline at Dur20, the routinely shorter final window (Figure 2A). Averaging slopes within participant gave a mean increase of +0.0080 per window (95% CI 0.0033 to 0.0125, *p* = 0.005), positive in 15 of 19 participants. The DURING-minus-PRE difference was +0.019 (*p* = 0.004; 14 of 19 positive). Because PRE always preceded meditation, this difference cannot separate meditation from session position. Interval counts and DFA fit ranges declined while persistence increased, which does not support a simple explanation based on longer interval series; detailed diagnostics are in Supplementary Section S1.1.

#### 3.1.2. Active and sham sessions show the same rise in persistence

Persistence rose as much under sham as under active stimulation. Figure 2D shows active-minus-sham differences in the change from PRE, with 95% bootstrap intervals. Of 16 DURING contrasts, one reached nominal significance (40 Hz at Dur10, −0.037, *p* = 0.039), and its Holm-adjusted *p* value was 0.628; every other adjusted value was 1. POST contrasts and within-stimulation slope contrasts gave the same picture. The active and sham Hurst slopes were +0.0066 and +0.0101 per window, so the sham slope was the steeper of the two. A shared rise like this can reflect meditation, elapsed time or arousal.

The typical active-minus-sham difference was small: across the 16 window contrasts, the median absolute group difference was 0.013, against a median participant-level contrast SD of 0.074. With 15–16 participants per comparison, changes smaller than this remain unresolved. For the eight phase contrasts, the smallest symmetric margins that contain the 90% bootstrap intervals were 0.031–0.046 exponent units (0.53–0.85 times the SD of participant contrasts), wide enough to leave a modest effect unresolved. None met an exploratory half-SD equivalence margin (Supplementary Section S1.2, Table S1). Statistical conclusions follow the specified sign-flip tests; occasional differences between test and bootstrap-interval criteria are documented in Supplementary Section S1.1.

#### 3.1.3. Persistence changes are associated with mystical-experience scores at 40 and 120 Hz

At the common reference threshold of 2.75 SD, nominally significant Spearman correlations between Hurst trajectory features and MEQ total score occurred in two active conditions: 40 Hz and 120 Hz (Table 1). These results motivated exploratory follow-up of their timing and threshold sensitivity, retaining sham as a comparison (Figure 3).

**Figure 3.**
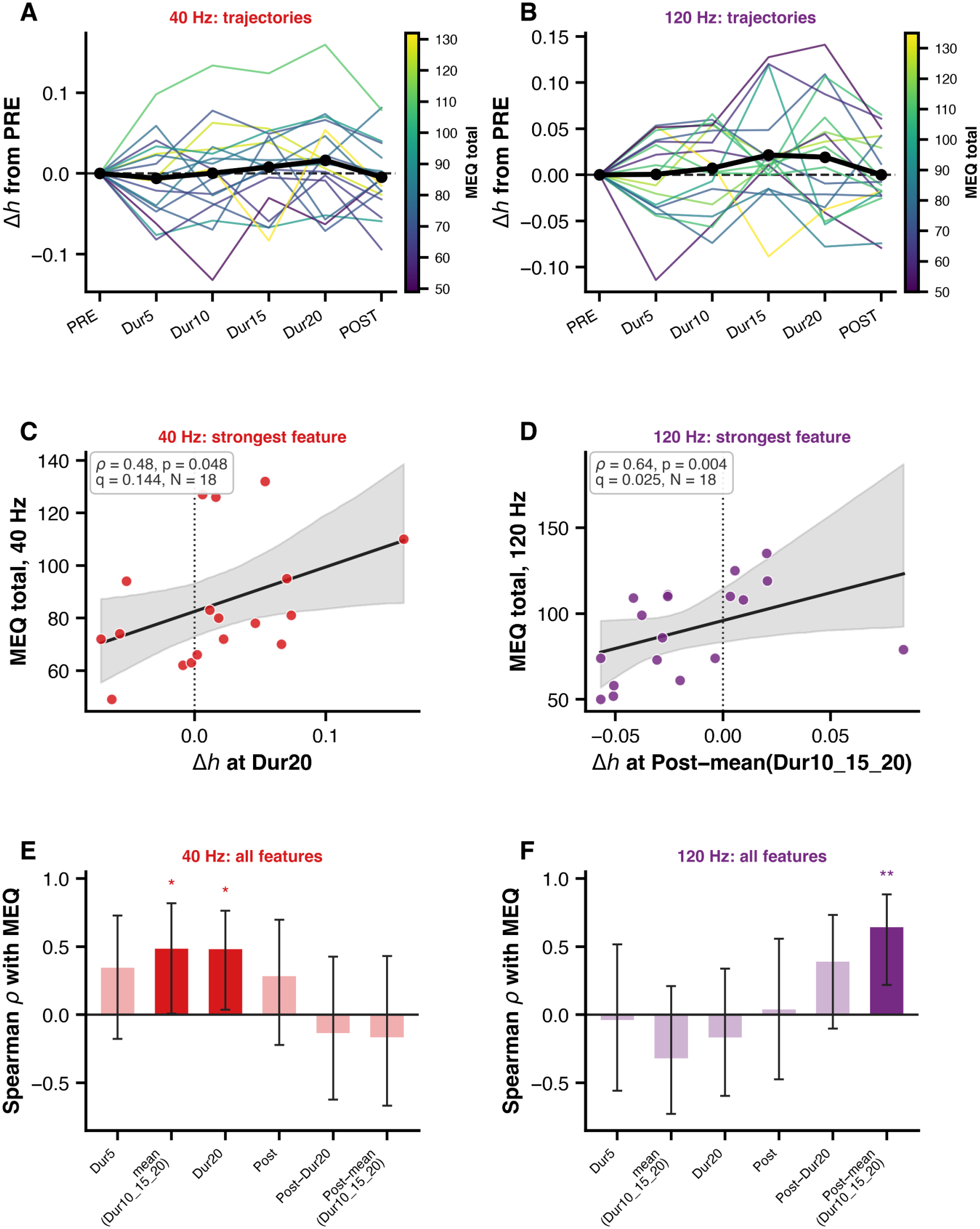
Broadband Hurst trajectories and MEQ associations at 40 and 120 Hz. **A, B)** PRE-referenced Hurst trajectories in the 40 Hz and 120 Hz conditions, one line per participant colored by MEQ total score, with the group mean in black. **C, D)** One cell in each condition, shown as a scatter: MEQ total score against the PRE-referenced exponent change at Dur20 for 40 Hz, and at Post−mean(Dur10_15_20) for 120 Hz, with least-squares fit and bootstrap 95% band. Each panel draws out one point in E or F so the underlying participant-level data are visible; the 40 Hz late mean in E has a similar correlation to Dur20. **E, F)** Every trajectory feature in each condition with bootstrap 95% intervals; bars at reduced opacity did not reach nominal significance. An asterisk marks a nominal permutation *p* below 0.05 and a double asterisk a cell that also meets the Benjamini-Hochberg threshold, as in Figure S1. These associations are exploratory. The broadband 40-Hz associations did not survive within-condition correction; the 120-Hz association survived correction across six features within its condition but was threshold-dependent. No active-versus-sham Hurst–MEQ interaction test was fitted, so these associations do not establish stimulation-specific coupling.

**Table 1.** Rank correlations between MEQ total score and the six Hurst trajectory features in each condition (Section 2.9): four changes from PRE and two late-to-POST differences. Late mean abbreviates mean(Dur10_15_20), and Post-mean abbreviates Post−mean(Dur10_15_20). Bold marks a nominal permutation p < 0.05; only the 120-Hz Post-mean cell meets the Benjamini–Hochberg threshold within its condition (q = 0.025). At 40 Hz the late mean and Dur20 cells are nominal but reach only q = 0.144.

| Condition | Dur5 | Late mean | Dur20 | Post | Post-Dur20 | Post-mean |
|---|---|---|---|---|---|---|
| 4 Hz | +0.26 | -0.20 | -0.06 | +0.10 | +0.10 | +0.21 |
| 10 Hz | -0.30 | -0.25 | -0.23 | -0.33 | -0.14 | +0.02 |
| 40 Hz | +0.34 | **+0.48** | **+0.48** | +0.28 | -0.14 | -0.17 |
| 120 Hz | -0.04 | -0.32 | -0.17 | +0.04 | +0.39 | **+0.64** |
| Sham | +0.48 | +0.07 | +0.02 | +0.06 | -0.32 | -0.22 |

##### 40 Hz, late stimulation (**Figure 3A, C, E**; Supplementary Table S2)

MEQ total score was positively associated with the PRE-referenced Hurst exponent averaged over the three later stimulation windows, mean(Dur10_15_20): Spearman *ρ* = 0.484, permutation *p* = 0.044, *N* = 18. A positive rank correlation was also observed for Dur20 (*ρ* = 0.481, *p* = 0.048), whereas Post was not nominally significant (*ρ* = 0.283, *p* = 0.250). Neither nominal cell met the Benjamini-Hochberg threshold across the six rank correlations within the condition (*q* = 0.144 for each).

##### 120 Hz, across the transition out of stimulation (**Figure 3B, D, F**; Supplementary Table S2)

Higher MEQ total scores were associated with a larger change in Hurst exponent from late stimulation to POST. The Post−mean(Dur10_15_20) feature gave Spearman *ρ* = 0.642, *p* = 0.004 and *q* = 0.025, the only broadband rank correlation to meet correction across the six features within its condition. This difference feature does not establish whether the association arose during late stimulation, during POST, or across both periods. Figure 3E and 3F show all six features for the two conditions; their temporal profiles are compared descriptively.

In sham, the Pearson correlation at Dur5 was nominally significant (*r* = 0.519, *p* = 0.033) but did not survive correction (Supplementary Table S2). Because no interaction test directly compared the MEQ–Hurst associations between active stimulation and sham, these within-condition associations do not establish stimulation-specific coupling. Selected nominal broadband estimates and descriptive active-minus-sham differences are reported in Supplementary Section S1.3, Table S2.

#### 3.1.4. Persistence holds across thresholds; the experience associations depend on them

Persistence above 0.5 was found in most windows at every threshold, whereas the experience associations depended on the threshold. Because reporting at a single threshold could conceal a dependence on it, both associations were recomputed across the 2.00 to 4.00 SD range. Across thresholds of 2.00–4.00 SD, the exponent exceeded 0.5 in 94.6–100% of windows with valid fits. The median declined from 0.723 to 0.610 as the median fitting range contracted from 2.98 to 1.41 decades, limiting comparisons of exponent magnitude across thresholds (Figure 4A; Supplementary Table S3).

**Figure 4.**
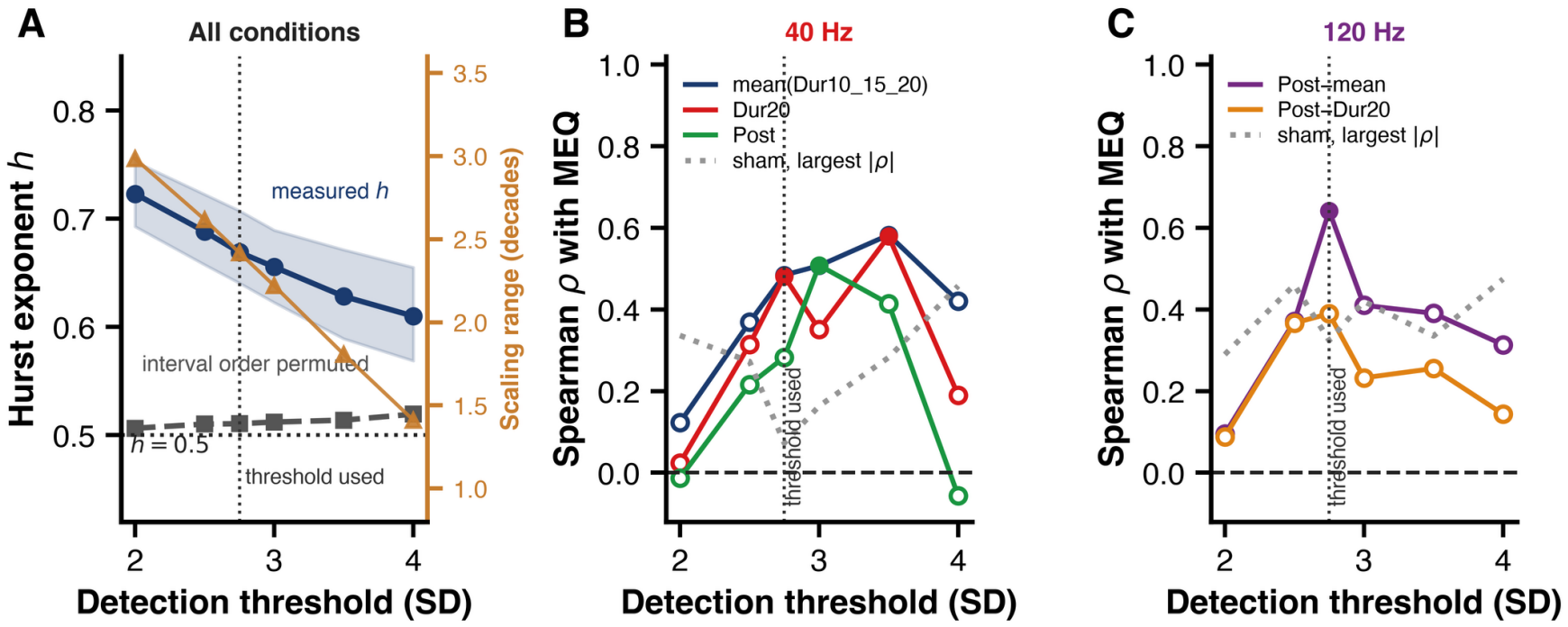
Threshold robustness. **A)** Median Hurst exponent, interquartile range and median interval-permuted control, pooled across conditions and phases; the right axis shows median scaling range. The horizontal reference is ℎ = 0.5. **B, C)** Spearman correlations with MEQ total score for the three selected features at 40 Hz and two at 120 Hz, with the largest absolute sham correlation among the corresponding features. Filled markers indicate nominal *p* < 0.05; open markers indicate *p* ≥ 0.05. Horizontal references mark zero. Dotted vertical lines mark the reported threshold of 2.75 SD in all panels.

At each threshold, the largest absolute correlation was selected from the three highlighted 40-Hz features and two 120-Hz transition features (Figure 4B, C; Supplementary Table S3). These maxima do not follow one fixed feature across thresholds. The 40-Hz maximum occurred at 3.50 SD (*ρ* = 0.582, *p* = 0.013, *q* = 0.044), reaching nominal significance at three of six thresholds. The 120-Hz association was nominally significant only at 2.75 SD, where it met within-condition correction (*q* = 0.025).

#### 3.1.5. Exploratory band-resolved results: the strongest associations are in alpha

We explored whether the broadband Hurst–MEQ associations varied by EEG frequency band (Figure 5). Event-train persistence exceeded interval-permuted controls in all six bands (Figure 5A, B). Bandwise Hurst magnitudes were not compared because filtering and event counts differ; pooled sampling and fit diagnostics are in Supplementary Section S1.5, Table S4.

**Figure 5.**
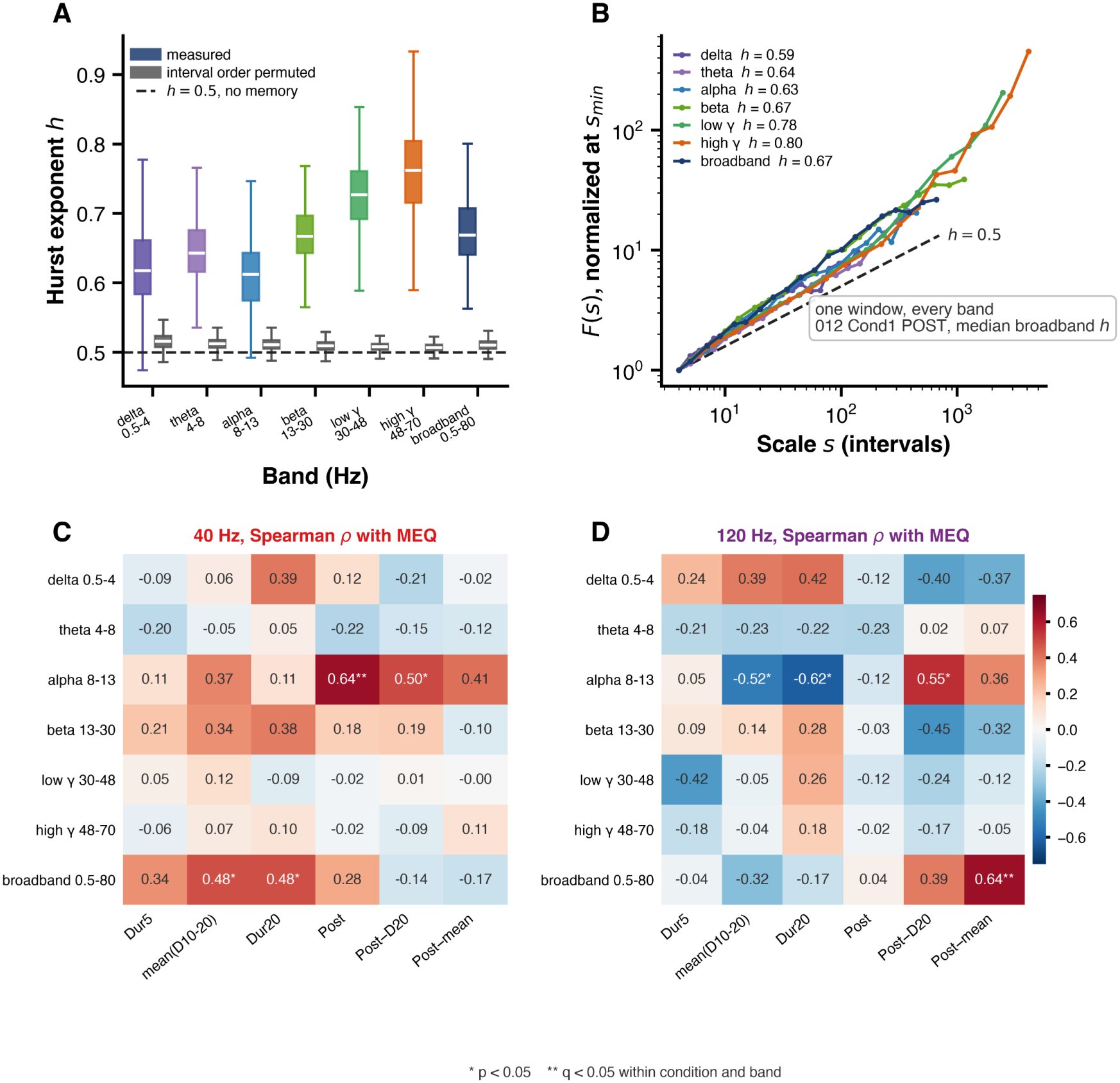
Exploratory band-resolved Hurst associations. **A)** Hurst exponent in each of the six bands and in the broadband series, over all windows, alongside interval-permuted controls. Filtering and event counts differ across bands, limiting comparisons of exponent magnitude. **B)** Detrended fluctuation fits for a single window measured in every band, normalized at the smallest scale, with the *h* = 0.5 reference. The window has the broadband exponent closest to the median. **C, D)** Rank correlations between MEQ total score and each trajectory feature, by band, for the 40 Hz and 120 Hz conditions, with the broadband row of Section 3.1.3 for comparison. Low gamma includes 40 Hz; 120 Hz is outside the analyzed frequency range. An asterisk marks a nominal permutation *p* below 0.05 and a double asterisk a cell meeting the Benjamini-Hochberg threshold across six rank correlations within that condition and band, as in Figure 3 and Figure S1.

At 40 Hz, the alpha-band Post feature showed a rank association with MEQ total score (*ρ* = 0.643, *p* = 0.004, *q* = 0.026, *N* = 18); the correction covers six features within that condition and band. At 120 Hz, alpha-band Dur20 was negative on both metrics, with corrected values falling either side of the threshold (*r* = −0.608, *p* = 0.008, *q* = 0.049; *ρ* = −0.620, *p* = 0.008, rank *q* = 0.051), so this cell is not stable to the choice of correlation metric; the late-to-post estimate was positive (Figure 5C, D). Supplementary Section S1.6, Table S5, gives all six alpha features for both conditions; Supplementary Figure S1 shows the full rank-correlation landscape.

These patterns are exploratory. The search covered 180 band-specific cells, whereas each reported *q* value corrects only six features within one condition and band. Across broadband and band-resolved analyses, 13 of 210 rank correlations were nominally significant against 10.5 expected by chance; permutation tests found neither the nominal count nor the largest block unusual (Supplementary Section S1.7, Table S6). The alpha findings therefore do not establish spectral specificity or exclude entrainment. The 40-Hz peak was attenuated during preprocessing, and 120 Hz lies outside the analyzed range.

The band-specific active-versus-sham comparisons tested mean changes rather than individual-differences associations. Four of 96 condition-by-band-by-window contrasts were nominally significant, but none survived Holm correction within its band or across all 96; no band-specific slope contrast survived correction. Detailed estimates are in Supplementary Section S1.5. Thus neither a band-specific stimulation effect nor a stimulation-specific explanation of the alpha associations was established.

### 3.2. Neuronal avalanches

Having characterized temporal persistence in the order of EEG events, we next examined how the same events organize into avalanches. Persistent ordering does not show how events cluster. A criticality account would lead one to expect scale-free cluster sizes and durations alongside long-range temporal correlations, so the avalanche analysis tests the second of these signatures in the same recordings.

#### 3.2.1. Avalanche distributions fit lognormal models better than power laws

Avalanche sizes and durations fit lognormal models better than power laws, and no setting produced scale-free distributions. The 2.75-SD threshold and 24 ms separation time are literature-derived reference settings. The following sweeps assess the stability of the fitted descriptors and the support for a scaling interpretation.

##### Detection-threshold dependence

At 24 ms, the fitted size exponent varied from 0.928 to 1.727 across 2.00–4.00 SD, compared with variation within approximately 0.15 reported by Jannesari et al. (2020). Neither size nor duration exponents plateaued, and the median duration exponent was below one at the three lowest thresholds (Figure 6A, B). Narrow fitting support limits the interpretation of these changes; example distributions are in Supplementary Figure S2.

**Figure 6.**
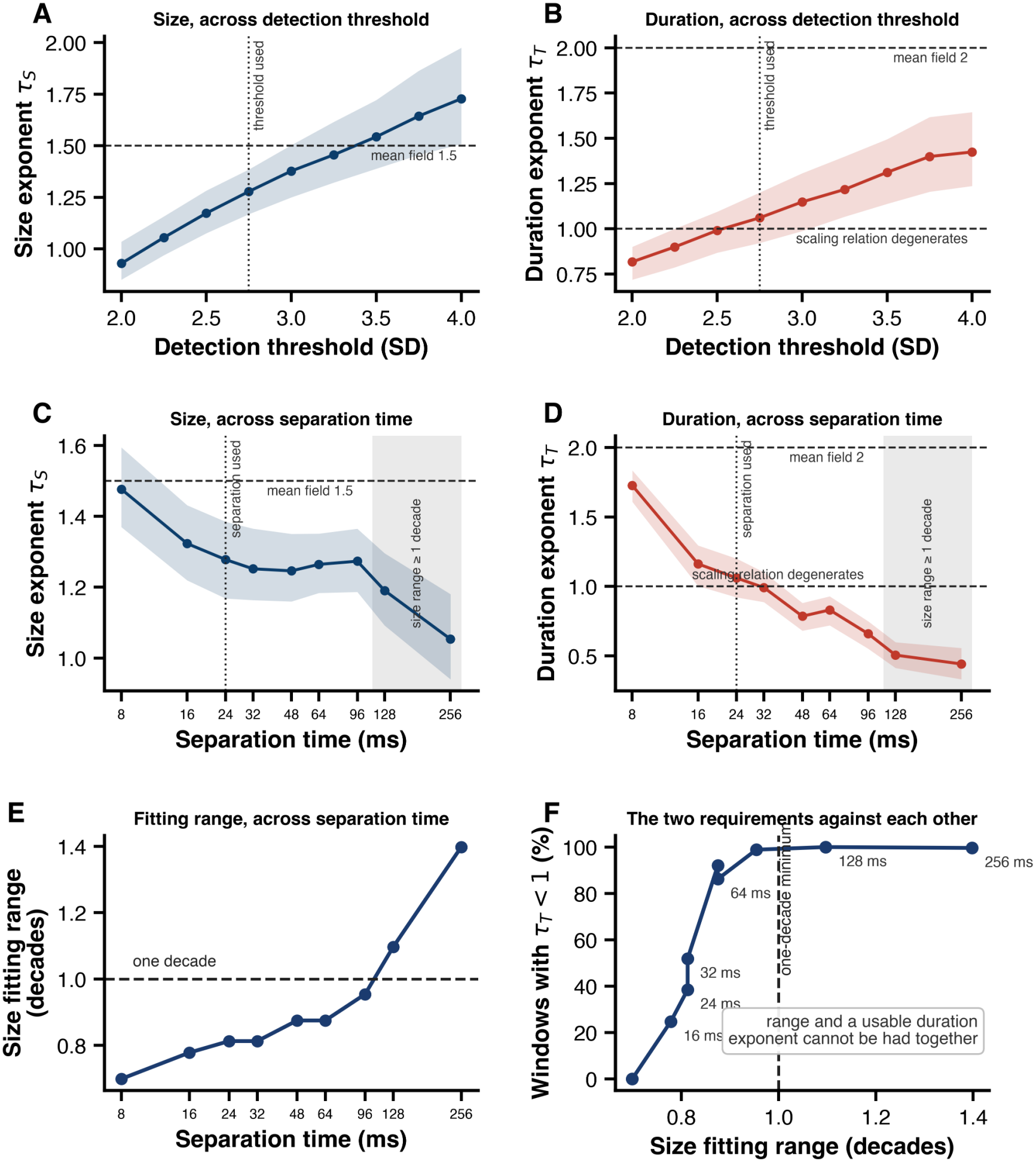
Avalanche-distribution sensitivity. **A, B)** Size and duration exponents across detection thresholds. **C, D)** Exponents across separation times. **E)** Size fitting range. **F)** Fitting range against the percentage of windows with *τ_T_* < 1. Curves show medians and interquartile ranges; dotted and dashed lines mark settings and reference values.

##### Separation-time dependence

Both exponents varied across 8–256 ms (Figure 6C, D). At 24 ms, median size fitting support was 0.81 decades. Figure 6E shows that it remained below one decade through 96 ms, reaching 1.10 decades at 128 ms and 1.40 at 256 ms. Meanwhile, the median duration exponent crossed below one between 24 and 32 ms. Figure 6F brings these diagnostics together: the only settings reaching one decade had duration exponents below one in approximately 100% of windows. Thus broader clustering increased fitting support only after the duration exponent became unsuitable for the intended positive scaling relation. No tested setting met both requirements; Supplementary Section S2.1 gives the detailed sweep results.

##### Model comparison

On the common finite support, power laws were rejected in 91.1% of size and 92.6% of duration windows. Lognormal models ranked best most often and were rejected least often (Table 2), but all three candidates were rejected in 17.7% and 37.2% of windows, respectively. A power law was both adequate and best-ranked in only 4.9% of size windows. Under this fitting procedure, avalanche sizes and durations were not scale-free; Supplementary Figure S3 illustrates the fitted support.

**Table 2.** Model adequacy and relative ranking for the observed avalanche distributions. Each cell gives rejected / best ranked, as percentages of 530 windows. Rejection means a bootstrap Kolmogorov–Smirnov p < 0.1; best ranked means the lowest AICc among the three models fitted on the same finite support. Thus 91.1 / 6.4 means the size power law was rejected in 91.1% of windows and ranked best in 6.4%. Ranking best does not establish an adequate fit, and a nonrejected power law alone does not establish scale-free organization.

| Distribution | Power law | Exponential | Lognormal |
|---|---|---|---|
| Size | 91.1 / 6.4 | 57.5 / 46.2 | 27.4 / 47.4 |
| Duration | 92.6 / 7.0 | 69.6 / 41.7 | 48.5 / 51.3 |

#### 3.2.2. The avalanche size exponent rises across the session in active and sham sessions

The fitted size exponent rose over the session in active and sham sessions alike, and none of the 64 window comparisons with sham survived correction across the full set. The following analyses describe fitted avalanche parameters and the empirical size–duration slope; their changes do not establish changes in criticality.

##### Session trajectories

The fitted size exponent rose during stimulation and declined at POST (Figure 7A). Its participant-level within-stimulation slope in active sessions was +0.022 per window (95% CI +0.007 to +0.037, *p* = 0.011) and in sham sessions +0.040 (95% CI +0.011 to +0.077, *p* = 0.015); no active-versus-sham slope contrast survived correction. The duration exponent remained close to one, with no comparable trend in active sessions (+0.011 per window, 95% CI −0.003 to +0.024, *p* = 0.154; Figure 7B). Active and sham sessions share these trajectories.

**Figure 7.**
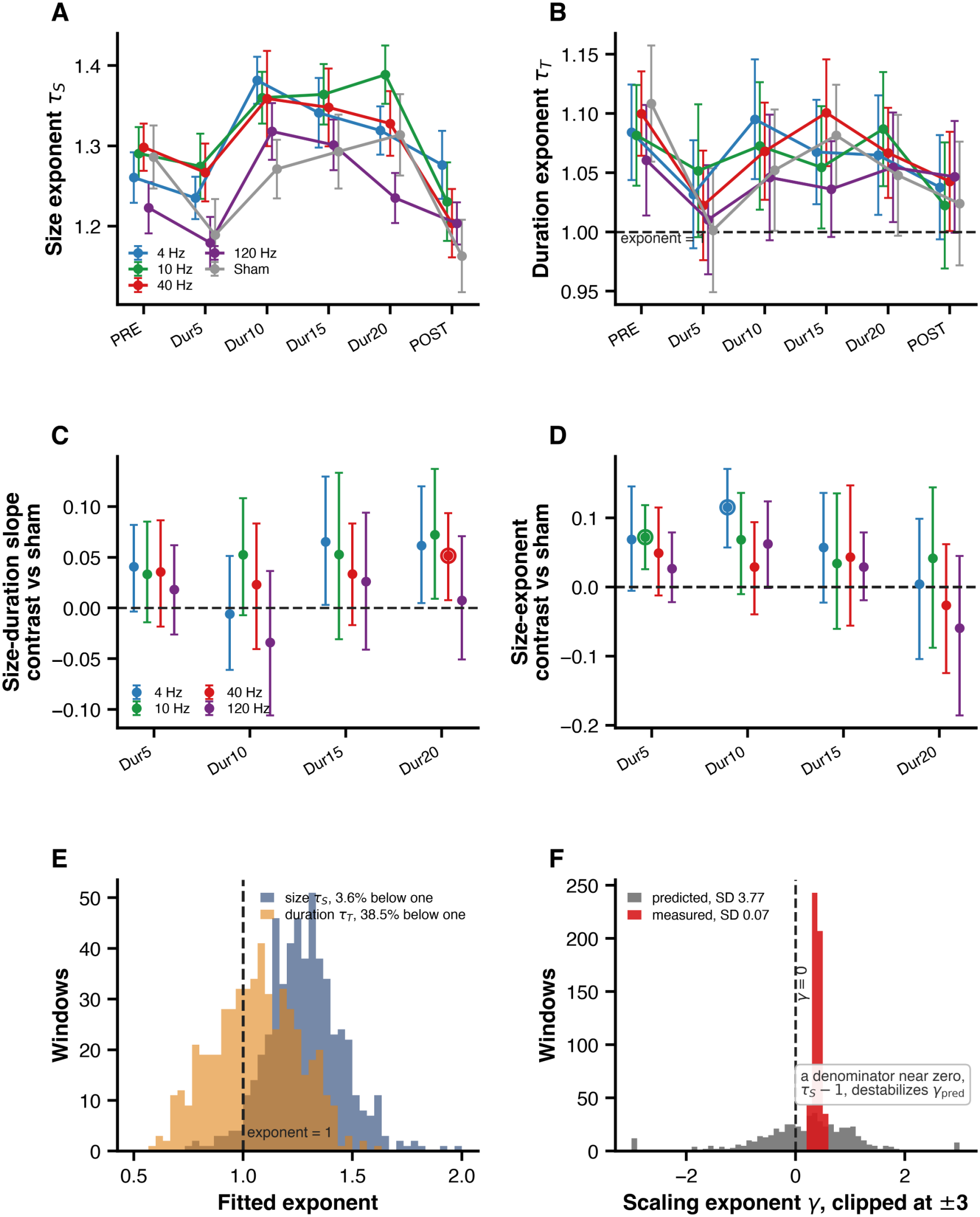
Session trends, sham contrasts and the scaling diagnostic. **A, B)** Size and duration exponents across the session by condition (mean ± SEM). **C, D)** PRE-adjusted active-minus-sham contrasts in the measured size-duration slope and size exponent; open rings mark nominal *p* < 0.05. **E)** Distributions of both exponents relative to one. **F)** *γ*_meas_, fitted from mean size versus duration, and *γ*_pred_, calculated from the two distribution exponents. A size exponent near one destabilizes the prediction through its denominator.

##### Sham-controlled contrasts

Four measures were compared with sham: size exponent, duration exponent, measured size–duration slope (*γ*_meas_) and mean size. Among 64 condition-by-window contrasts, four reached nominal significance and one met Holm correction within its measure (Figure 7C, D): the size exponent at 4 Hz and Dur10 (+0.115, 95% CI 0.057 to 0.171, *p* = 0.0031, adjusted *p* rounded to 0.050, *N* = 15). It did not survive correction across all 64 comparisons; the smallest adjusted value was 0.199.

The measured slope at 40 Hz and Dur20 (+0.052, 95% CI 0.008 to 0.094, *p* = 0.040, adjusted *p* = 0.647, *N* = 16) was nominally significant but did not meet correction within its measure. Both results are treated as exploratory.

Measured-slope contrasts were positive in 14 of 16 cells, including every DURING window at both 40 Hz and 10 Hz. This descriptive pattern was not confined to 40 Hz, and the dependent cells are not independent replications. The duration exponent had no nominal window contrast; mean size had one, which did not survive correction. No within-stimulation slope contrast survived correction. Supplementary Section S2.3 gives additional trajectory and slope estimates; Table S7 reports the four nominal window contrasts with both correction families.

#### 3.2.3. Much of the cross-channel clustering comes from neighboring electrodes

The exponent relation gave no stable estimate, the shape analysis gave an exponent of 1.03 against the mean-field value of 2, and much of the apparent cross-channel clustering came from neighboring electrodes.

##### Measured and predicted scaling

The measured slope describes how mean avalanche size varies with duration. Critical scaling would additionally require agreement with *γ*_pred_ = (*τ_T_* − 1)/(*τ_S_* − 1), calculated from the marginal distribution fits. The size exponent was below one in 3.6% of primary-fit windows and the duration exponent in 38.5% (Figure 7E). A size exponent near one makes the denominator small, whereas a duration exponent crossing one changes the numerator’s sign. The predicted slope had mean −0.033 and SD 3.77, whereas the measured slope had median 0.395 and SD 0.071 (Figure 7F). Their difference was therefore not interpreted as a reliable physiological distance from criticality.

##### Cross-channel alignment and spatial redundancy

Surrogates asked whether clustering depended on alignment between channels rather than the density of pooled events alone (Touboul and Destexhe, 2010). Independent channel shifts reduced median window-level mean size from 4.44 to about 1.8, so cross-channel alignment contributed substantially to the apparent size. Whether that alignment reflects neural interactions or sensor mixing remains unresolved. Simultaneous pairs were 155 times more frequent than in the circular-shift surrogate below 4 cm, twice as frequent at 12 to 14 cm, and rarer than surrogate beyond about 14 cm, with 88% of them within 8 cm. This distance dependence is consistent with field spread but does not distinguish it from spatially organized neural activity. Merging simultaneous events on nearby electrodes reduced the observed-to-surrogate size ratio from 2.39 to 1.57 at 5 cm and 1.48 at 9 cm, where 60% of events remained. What survived that correction was small but general: observed mean size still exceeded its surrogate in 96.2% of windows and in every one of the 19 participants, by a participant-level mean of +0.80 events. Holding in all 19 means the residual is not carried by a few recordings, although it could still reflect field spread beyond the merging radius rather than cascading activity. Detailed surrogate rankings and spatial controls are in Supplementary Table S8 and Figure S4.

##### Shape collapse

Profiles from six duration bins spanning 0.69 decades collapsed best at *γ*_shape_ = 1.03, close to the circular-shift estimate of 1.00. The profiles were U-shaped, with prominent endpoints imposed by the clustering rule; removing endpoints gave an estimate of 0.96. Measured on the same six bins, the size-duration slope was 1.037, numerically close to the shape estimate. The lower per-window median of 0.395 uses different fitting ranges and is not directly comparable to this pooled slope. Both pooled estimates remain far from the mean-field value of 2. Together with the short duration range, this provided no independent support for critical scaling. Supplementary Figure S5 and Table S9 give the profiles, fit errors and endpoint diagnostics.

## 4. Discussion

We analyzed one EEG event train at two levels: the order of the intervals between events and their grouping into avalanches. Four findings stand out. First, event timing was persistent, with every window showing a Hurst exponent above 0.5 and above its shuffled control. Second, persistence increased across the stimulation period, but it did so under sham as well, and no active-versus-sham Hurst contrast survived correction. Third, the same recordings showed no scale-free avalanche organization: power laws were usually rejected and the scaling analyses did not converge, although the fitted size exponent increased during stimulation in active and sham sessions. Fourth, in exploratory analyses, higher mystical-experience scores accompanied greater persistence during later stimulation at 40 Hz, without surviving correction, and a larger late-to-post change in persistence at 120 Hz at the reference threshold. Taken together, the clearest result is temporal structure in event timing that grows over a meditation session, shared by active and sham stimulation and without signs of critical scaling.

### 4.1. Session changes and sham comparisons in both analyses

#### Hurst analysis

Interval persistence increased during stimulation, with an increase also present under sham. No baseline-adjusted active-versus-sham Hurst contrast survived correction. This shared session trajectory cannot isolate meditation from elapsed time or arousal. The smallest symmetric margins containing the 90% bootstrap intervals span 0.53 to 0.85 contrast standard deviations across the eight phase contrasts, and no contrast met a half-standard-deviation equivalence margin, the smallest two-one-sided-test *p* being 0.069 (Supplementary Section S1.2). These uncertainty intervals establish neither a PBM effect on interval persistence nor equivalence between active and sham. Metabolic and hemodynamic responses were not measured here.

#### Avalanche analysis

The fitted size exponent also increased during stimulation in active and sham sessions. One avalanche window contrast met correction within its individual measure, but it did not survive correction across all four measures. The measured avalanche size–duration slope was positive in 14 of 16 active-minus-sham window contrasts, including all windows at 40 and 10 Hz, without establishing frequency specificity or a confirmed stimulation effect.

#### What a change in interval persistence would mean

A higher Hurst exponent means that long and short gaps between threshold crossings cluster in time instead of arriving independently. The event train carries memory over many seconds: stretches of dense collective activity and stretches of sparse activity each persist rather than alternating at random. On its own, that fits a slower, more temporally correlated regime, of the kind the criticality literature associates with longer autocorrelation times and greater susceptibility to input. Three limits apply here. First, the increase appears under sham as well, so it tracks the meditation session more than the stimulation. Second, interval persistence is not itself a measure of criticality, and the avalanche checks reported below did not show scale-free organization in the same recordings. Third, persistence in interval ordering differs from persistence in oscillation-amplitude envelopes, which Irrmischer et al. (2018) report decreasing during focused-attention meditation. The defensible statement is that the event train becomes more temporally structured over a meditation session, that PBM was not shown to add to that, and that no criticality claim follows.

#### How the two analyses fit together

The two measures describe different aspects of one signal. Interval persistence concerns serial dependence across long runs of successive gaps, whereas avalanche measures concern how events separated by less than 24 ms form clusters. Accounts of near-critical dynamics link long-range temporal correlations with scale-free avalanches (Poil et al., 2012; Palva et al., 2013). In the present recordings only temporal persistence was supported. The Hurst exponent and the fitted size exponent both increased over the session, but the avalanche distributions were not adequately described by power laws, so the change in the size exponent cannot be read as movement toward or away from criticality. This result does not contradict the earlier link between the two signatures. Palva et al. (2013) estimated long-range correlations in source-reconstructed signals, chiefly from oscillation-amplitude envelopes, where avalanche distributions followed power laws; the present measures are interval-based, sensor-level and not supported by power-law fits. Changes in either measure here do not establish a change in criticality. Follow-up work on the avalanche slope should establish its fit stability and prespecify the outcome and correction family before testing it in new data.

The Hurst increase differs in direction from the reduction in oscillation-envelope temporal correlations during focused-attention meditation reported by Irrmischer et al. (2018). The measurements differ: envelope DFA concerns fluctuations of oscillation amplitude, whereas the present DFA concerns ordered intervals between threshold crossings. Nor does a DFA–spectral-slope relation for a given signal make an interval-based exponent a substitute for the aperiodic spectral exponent. The companion analysis provides a same-recording comparison with spectral amplitude and alpha peak dynamics, but not with oscillation-envelope DFA; these measures should not be treated as proxies for interval-based Hurst persistence. Whether their persistence changes in opposite directions within the same meditation session remains untested.

#### Why a session-wide change need not depend on stimulation

Four dynamical mechanisms could produce a trajectory that active and sham sessions share. They are hypotheses from the criticality literature; this dataset does not test them, and each of them leaves open the plainer explanation that the study lacked the power or the dose to detect a modest effect.

##### Drive sets the operating point

In branching-network models with slow homeostatic feedback, the strength of external input moves a network between distinct dynamical regimes (Zierenberg et al., 2018), and spike data recorded in vivo in several species match a driven, slightly subcritical state (Priesemann et al., 2014). A focused-attention session is a sustained internal drive. Against it, 20 minutes of pulsed light at a time-averaged 50 mW/cm² at the scalp emitters is a small additional input.

##### Homeostasis absorbs small perturbations

In freely behaving rats, visual-cortex networks pushed away from criticality by visual deprivation returned to it within 48 h, and the authors implicate inhibitory plasticity (Ma et al., 2019). That is a recovery from a large perturbation on a slow timescale. Whether faster homeostatic mechanisms compensate a mild perturbation within a session is an open question that these data cannot answer.

##### The critical regime is broad

If modular connectivity stretches criticality into an extended critical-like region (Moretti and Muñoz, 2013), persistence changes slowly with the control parameter, so a small shift in excitation or inhibition would change the Hurst exponent only slightly. Under quasicriticality, external input moves the system away from the critical point along a Widom line, with exponents that change gradually (Fosque et al., 2021). Both views predict small, graded changes, which fits a trajectory that is real but modest.

##### Individual setpoints dominate

Long-range temporal correlations in oscillation amplitude are heritable, with up to about 60% of the variance in detrended fluctuation exponents attributed to genetic factors (Linkenkaer-Hansen et al., 2007). That result concerns amplitude envelopes, not interval-based exponents, so extending it to the present measure is an assumption. If it holds, individual setpoints are stable, and a within-person modulation has a narrow range to move through. The Conclusion lists the predictions that would separate these accounts.

### 4.2. Hurst persistence and subjective experience

We restricted the exploratory MEQ analyses to Hurst persistence, for which interval-permutation controls and detrending checks supported temporal ordering. Avalanche–MEQ associations were not pursued because the fitted distribution exponents were sensitive to analysis settings and the measurement stability of the size–duration slope had not been established.

At 40 Hz, greater MEQ scores accompanied larger PRE-referenced Hurst persistence during late stimulation. At 120 Hz, higher scores accompanied a larger late-to-POST Hurst difference; this association does not identify whether late stimulation, POST, or both drove it. Within-condition associations can coexist with a nonsignificant mean active-versus-sham Hurst contrast, but they do not establish different responses to stimulation across participants or show that PBM caused a more intense experience.

The distinction from sham remains unresolved because no interaction test directly compared the MEQ–Hurst associations. The 40-Hz broadband findings did not survive within-condition correction, and the corrected 120-Hz result was confined to the reference threshold. Candidate alpha-band Hurst associations likewise did not establish spectral specificity. Their correction families did not cover the full search across conditions, bands, features and thresholds. A confirmatory study should prespecify a Hurst trajectory feature and detection threshold and directly test whether its relationship with experience differs between active stimulation and sham.

The band-resolved analyses explored whether Hurst–experience associations were concentrated in frequency bands containing the stimulation frequency. This provided an indirect examination of a possible entrainment account, but did not measure synchronization to the stimulation or establish or exclude entrainment.

### 4.3. Relation to the companion spectral analysis

The companion spectral analysis and the present event-based analysis describe different aspects of the same recordings. The companion study found the clearest acute group-level spectral redistribution at 4 and 10 Hz, characterized by increased relative delta and theta power with reduced relative alpha during stimulation; a similar slowing pattern was also present under sham, and no active-versus-sham slowing contrast survived correction (Bastiaens et al., under review at NeuroImage). In the present analysis, interval persistence and the fitted avalanche size exponent also changed across the stimulation period in active and sham sessions, while no within-stimulation slope difference from sham survived correction. Spectral composition, event-interval ordering and event-cluster statistics can therefore all evolve across a session, but a within-session change in any representation does not by itself establish an effect of active stimulation. At 40 Hz, higher MEQ scores accompanied lower relative alpha in the companion analysis and greater broadband interval persistence here. This correspondence identifies candidate features for joint investigation. The broadband Hurst associations did not survive within-condition correction, and no direct relationship between relative alpha and Hurst persistence was tested. A shared mechanism and stimulation-specific coupling therefore remain unresolved.

The experience associations showed partial temporal correspondence across the two methods. The companion study found higher MEQ total scores after 40 and 120 Hz than after sham and related individual differences in those conditions to source relative-alpha trajectories (Bastiaens et al., under review at NeuroImage). At 40 Hz, higher MEQ scores accompanied lower relative alpha during later stimulation in the companion analysis (late-window Spearman *ρ* = −0.663, *q* = 0.016); here, higher scores accompanied greater broadband interval persistence during later stimulation, although the broadband Hurst associations did not survive within-condition correction (*ρ* = 0.481–0.484, *q* = 0.144). At 120 Hz, the companion association concerned an increase in relative alpha from Dur20 to POST (Pearson *r* = 0.604, *q* = 0.048), whereas the corrected Hurst association concerned POST relative to the mean of the three later stimulation windows (Spearman *ρ* = 0.642, *q* = 0.025). The analyses therefore identify similar broad periods of interest–later stimulation at 40 Hz and the transition into POST at 120 Hz–while measuring different EEG properties.

This temporal correspondence is hypothesis-generating rather than confirmatory. The analyses share participants, recordings, MEQ scores and trajectory definitions, and no direct participant-level relationship between relative alpha power and Hurst persistence was tested. Lower alpha power and greater interval persistence should therefore not be interpreted as two measurements of one state or mechanism. Sham specificity is unresolved rather than excluded. The companion study’s alpha-trajectory active-versus-sham contrasts and its alpha–MEQ interaction tests both failed FDR correction, and it reports them as inconclusive rather than null, because at this sample size the interaction intervals remain wide enough to be compatible with a substantial coupling difference. The present study did not fit a corresponding Hurst–MEQ interaction at all. Neither analysis therefore supports equivalence between active stimulation and sham. Spectral power describes how signal amplitude is distributed across frequencies, interval-based Hurst describes serial dependence in event timing, and avalanche analysis describes the clustering and scaling of those events. Their differing results are compatible, and a preregistered joint model would be needed to determine whether the measures covary or explain distinct variation in experience. Neither analysis directly measured neural synchronization to the stimulation pulses.

### 4.4. Avalanche organization and critical scaling

In the avalanche analysis, power laws were usually rejected on the selected size and duration support, and extending the fitting range did not yield stable exponents suitable for the intended scaling interpretation. Lognormal models were more often preferred but were not universally adequate. The avalanche exponent-relation prediction was unstable, and the shape-collapse exponent was close to that of shifted controls. The temporal persistence detected by the Hurst analysis remains compatible with these findings because persistent interval ordering does not require power-law cluster sizes.

These avalanche results do not establish that the underlying neural dynamics are non-critical. Scalp EEG mixes sources through overlapping measurement fields; sampling and measurement overlap can bias avalanche properties (Pinheiro Neto et al., 2022). Cross-channel alignment contributed to observed cluster sizes, but nearby coincidence accounted for much of that excess, and residual field spread remained possible. The positive statement these data support is therefore about the measurement rather than about cortex: at this electrode density, with simultaneous pairs 155 times more frequent than surrogate below 4 cm, the scalp event train does not provide a scale at which scale-free avalanche organization can be assessed. Clustering a dense point process can reproduce avalanche-like statistics without cascading dynamics (Touboul and Destexhe, 2010), which is the possibility these controls were built to address. These conclusions apply to the sensor-level avalanche events and fitting procedures. Source-space analyses with explicit leakage controls could assess their generality; source reconstruction alone would not ensure it.

### 4.5. Shared and analysis-specific limitations

#### Shared design limitations

Both analyses were exploratory and not preregistered. Session trends were developed after inspection. Sample sizes were 15 to 16 for the active-versus-sham comparisons in both analyses, limiting precision; absence of a corrected contrast does not demonstrate equivalence. Both analyses used windows defined on the retained sample sequence rather than the acquisition clock, so artifact removal can alter temporal correspondence across recordings. Negative-event polarity was not varied, and interpolation and average referencing remain part of the shared event definition. The transition to POST also combined stimulation cessation with a change from meditation to rest, limiting interpretation of post-stimulation changes in either analysis. Comparisons with the companion analysis reuse the same participants, recordings, questionnaire scores and trajectory definitions; they are not independent replication, and the correction families in either paper do not cover the combined search across both analyses.

#### Hurst-specific limitations

DFA fit quality and shuffled controls support the interval analysis but do not establish stationarity. MEQ correlations were developed after inspection, with 17 to 18 participants per condition. Correction across six Hurst features within a condition does not account for the additional searches over conditions, representations and thresholds. The broadband 40-Hz associations did not survive within-condition correction; the corrected 120-Hz association was nominal only at the reported threshold. Alpha-band Hurst associations have their own restricted correction families. These limitations remain even when neighboring features show similar patterns.

The MEQ described each session as a whole, so window-specific Hurst associations cannot localize subjective experience to that window. In particular, the late-to-POST Hurst association cannot be attributed to stimulation offset alone. A future design should separate the task transition from stimulation cessation.

#### Avalanche-specific limitations

The measured size–duration slope lacked retained fit-quality diagnostics. Clustering in the primary fits was not terminated at preprocessing boundaries, although merges spanning a cut account for 0.006% of all merges (Section 2.7). Fitted size and duration exponents were sensitive to the extraction settings, and marginal power-law adequacy was generally poor. These limitations constrain their interpretation as indicators of critical scaling; the descriptive session and active-versus-sham estimates require further measurement validation.

## 5. Conclusion

The timing of EEG events carries two kinds of structure that behave differently. The order of inter-event intervals is persistent, and persistence strengthens across a meditation session, so that dense and sparse stretches of collective activity each last longer as the session goes on. The grouping of the same events into avalanches is better described by lognormal than by power-law models, even though the fitted size exponent rises over the same period. Temporal persistence therefore marks how these sessions unfolded; it is not, on its own, a marker of criticality.

Both trajectories appeared under sham as readily as under active stimulation. We offer a dynamical reading of this as a hypothesis for future tests, not as a result. If meditation is the dominant drive on the network, it sets the operating point, and a weak, brief optical input has little left to change. Homeostatic mechanisms, which restored near-critical dynamics after a much larger perturbation in rats (Ma et al., 2019), would compound that effect. A broad, extended critical-like regime, as predicted for modular brain networks (Moretti and Muñoz, 2013), would make persistence insensitive to small shifts in the control parameter, and quasicritical theory predicts that sustained input moves exponents gradually away from the critical point (Fosque et al., 2021). Stable individual setpoints, suggested by the heritability of long-range temporal correlations in oscillation amplitude (Linkenkaer-Hansen et al., 2007), would narrow the range a single session can shift. These accounts make different predictions.

Stimulation delivered outside a meditation task, or at higher dose, should move persistence if the drive account is right. If homeostasis is the buffer, a brief perturbation of persistence should decay within minutes, which continuous within-session tracking could show. If individual setpoints dominate, baseline persistence should predict an individual’s response, which a larger sample could test.

These are not the only explanations. With 15–16 participants per contrast, a modest PBM effect could remain below our resolution, and device, dose or timing could matter. The experience associations at 40 and 120 Hz depend on the detection threshold and have no direct active-versus-sham test, so they are leads for a preregistered follow-up that fixes one feature and one threshold and includes a non-meditation arm. That arm is the missing comparison: only a design that separates meditation from stimulation can say which of the two moves event timing.

## Data and code availability

The analysis code and associated materials will be made available upon acceptance of the paper.

The raw EEG recordings are held by Vielight Inc. and are available from the corresponding authors on reasonable request, subject to the participant consent obtained for the parent study.

## Author contributions

MZ and RZ conceived and designed the study. GL, ST and RZ acquired the data. MZ performed the analysis and wrote the manuscript. All authors reviewed the manuscript.

## Ethics statement

The study involving human participants was reviewed and approved by the Advarra Institutional Review Board (protocol Pro00065969). All participants provided written informed consent to participate in the study.

## Acknowledgments

Generative AI statement

The authors used Claude (model Claude Sonnet 5.5, Anthropic; accessed through Claude Code) for language editing, drafting support, literature search and manuscript preparation, and take responsibility for the content.

