## Supplementary Material for "EEG temporal persistence and avalanche statistics during meditation: an exploratory sham-controlled photobiomodulation crossover study"

#### S1. Long-range temporal correlations

##### S1.1 Persistence diagnostics and session contrasts

**Detrending and stationarity.** Using a common minimum scale of ten intervals, median Hurst exponents were 0.668, 0.672 and 0.673 for linear, quadratic and cubic detrending, respectively; all estimates exceeded 0.5. The median ratio of mean intervals in the second versus first half of each series was 1.095 (IQR 0.899–1.336). The augmented Dickey–Fuller test rejected its unit-root null in all 530 windows, while KPSS rejected its level-stationarity null in 222 (41.9%) at the nominal 0.05 level. The two stationarity tests therefore gave different results.

**Session estimates.** Pooled Hurst medians were 0.666, 0.673, 0.686 and 0.679 from Dur5 through Dur20. Active-minus-sham within-stimulation slope estimates ranged from –0.0087 to +0.0011 per window.

Interval counts and fit ranges changed in the opposite direction to the exponent. Interval counts fell by 593 per window (95% CI –814 to –376, $p < 0.0001$; 17 of 19 participants negative), and the DFA scaling range narrowed by 0.059 decades per window (95% CI –0.081 to –0.038, $p < 0.0001$; 17 of 19 negative), while the exponent rose. The per-recording association between the exponent slope and the interval-count slope was weak and negative (Spearman -0.16 across 87 recordings).

**Series length held constant.** Because windows are defined on retained samples, the number of intervals available to the DFA fit varies across window positions, and the session trend was refitted with that quantity held fixed. Each recording’s four DURING windows were truncated to the smallest interval count among them, so interval count and DFA scaling range are constant across windows by construction. The within-stimulation slope was +0.0078 per window (95% CI +0.0033 to +0.0128, $p = 0.004$; positive in 16 of 19 participants) and the Dur5-to-Dur20 change was +0.020 (95% CI +0.008 to +0.034, $p = 0.005$), against +0.0080 (95% CI +0.0033 to +0.0125, $p = 0.005$; 15 of 19) and +0.022 in the unconstrained fit. The trend therefore does not depend on how much data each window retained.

**Montage without interpolation.** The same analysis on a fixed 25-channel montage using only channels present without reconstruction gave 464 windows in 19 participants. Median Hurst exponent was 0.645 (IQR 0.613–0.681) against 0.669 (0.640–0.707) on the interpolated 54-channel montage, with median shuffled control 0.513 against 0.510, median fit $R^2$ 0.993 against 0.995 and median scaling range 2.19 against 2.42 decades. Every window exceeded 0.5 in both arms, and exceeded its own shuffled control in 463 of 464 windows without interpolation and in 530 of 530 with it. Interpolation therefore raises the exponent by approximately 0.024, in the direction expected if reconstruction duplicates neighboring signals, and changes no conclusion. The non-interpolated arm is not primary because single-missing-channel exclusions reduce the sham-controlled phase contrasts to 8 to 12 complete participants, against 16 with interpolation.

**Test and interval criteria.** The sign-flip test and the bootstrap interval agree on every Hurst cell: no contrast combines $p \geq 0.05$ with an interval excluding zero. The reported decision rule used the sign-flip test. All four 40-Hz and 120-Hz window contrasts were negative; every 120-Hz interval included zero, and among the 40-Hz windows only Dur10 excluded it, by 0.006, with sign-flip $p = 0.039$.

#### S1.2 Precision of sham-controlled Hurst contrasts

Table S1 gives the 90% percentile bootstrap interval for each phase contrast. The smallest symmetric equivalence margin containing that interval is the larger absolute endpoint; dividing it by the SD of participant contrasts gives the margin in SD units. The last column reports a separate bootstrap two-one-sided test against a reference margin of half that SD.

**Table S1.** *Smallest symmetric margins containing the 90% bootstrap intervals for the sham-controlled Hurst contrasts, in exponent units and as fractions of the contrast standard deviation.* All cells use $n = 16$ participants. TOST $p$ tests equivalence against a margin of half a contrast standard deviation.

| Condition | Phase | Mean contrast | 90% interval | Margin | In SD | TOST $p$ |
| --- | --- | --- | --- | --- | --- | --- |
| 4 Hz | DURING | -0.009 | -0.031 to +0.013 | 0.031 | 0.55 | 0.080 |
| 4 Hz | POST | +0.011 | -0.008 to +0.031 | 0.031 | 0.62 | 0.121 |
| 10 Hz | DURING | -0.009 | -0.034 to +0.017 | 0.034 | 0.53 | 0.069 |
| 10 Hz | POST | -0.010 | -0.039 to +0.019 | 0.039 | 0.54 | 0.069 |
| 40 Hz | DURING | -0.023 | -0.046 to +0.003 | 0.046 | 0.75 | 0.307 |
| 40 Hz | POST | -0.025 | -0.046 to -0.003 | 0.046 | 0.85 | 0.439 |
| 120 Hz | DURING | -0.013 | -0.038 to +0.013 | 0.038 | 0.59 | 0.106 |
| 120 Hz | POST | -0.014 | -0.039 to +0.014 | 0.039 | 0.58 | 0.109 |

#### S1.3 Broadband associations with subjective experience

Six trajectory features were correlated with MEQ total score using Pearson and Spearman correlations, with 10,000-permutation $p$ values and Benjamini–Hochberg correction across six features within each condition, separately for each correlation metric. Sample sizes were 17–18 in active conditions, depending on the feature, and 17 in sham.

Table S2 reports cells with nominal $p < 0.05$ on either metric. Late mean denotes mean(Dur10_15_20). Dur5, late mean, Dur20 and Post are changes from PRE; the two transition features are differences between windows, in which PRE cancels.

**Table S2.** *Selected nominal broadband associations with MEQ total score. Separate $p$ and $q$ values are reported for Pearson and Spearman correlations.* Bold marks a nominal $p < 0.05$ together with its correlation, and a $q$ meeting the Benjamini-Hochberg threshold.

| Condition | Feature | $n$ | $r$ | $p_r$ | $q_r$ | $\rho$ | $p_\rho$ | $q_\rho$ |
|---|---|---|---|---|---|---|---|---|
| 40 Hz | Late mean | 18 | 0.452 | 0.059 | 0.248 | **0.484** | **0.044** | 0.144 |
| 40 Hz | Dur20 | 18 | 0.406 | 0.097 | 0.248 | **0.481** | **0.048** | 0.144 |
| 120 Hz | Post–late mean | 18 | 0.438 | 0.063 | 0.378 | **0.642** | **0.004** | **0.025** |
| Sham | Dur5 | 17 | **0.519** | **0.033** | 0.198 | 0.476 | 0.053 | 0.321 |

The descriptive active-minus-sham coupling-slope differences were +7.5 and +6.1 MEQ points per standard deviation for the 40-Hz late mean and Dur20 features, and +13.3 and +11.3 for the 120-Hz Post–late mean and Post–Dur20 features, respectively. No interaction test was fitted.

##### S1.4 Threshold robustness

Table S3 summarizes threshold sensitivity of pooled Hurst estimates and selected MEQ associations. The MEQ summary focuses on 40 Hz and 120 Hz because these were the only active conditions with nominally significant rank correlations at 2.75 SD (main Table 1), with sham retained for comparison. Hurst estimates pool all five conditions.

**Table S3.** *Threshold sensitivity of pooled Hurst estimates and selected MEQ associations.* Permuted exponents, fitting ranges (decades) and interval counts are medians; percentages use windows with valid fits. Bold marks correlations with nominal $p < 0.05$.

| SD | Median $h$ | Permuted | $h > 0.5$ | Range | Intervals | 40 Hz $\rho$ | p | 120 Hz $\rho$ | p | Sham $\lvert\rho\rvert$ |
|---|---|---|---|---|---|---|---|---|---|---|
| 2.00 | 0.723 | 0.506 | 100.0% | 2.98 | 15,429 | 0.123 | 0.620 | 0.095 | 0.709 | 0.336 |
| 2.50 | 0.688 | 0.510 | 100.0% | 2.62 | 6,632 | 0.369 | 0.130 | 0.371 | 0.130 | 0.272 |
| 2.75 | 0.669 | 0.510 | 100.0% | 2.42 | 4,193 | **0.484** | **0.044** | **0.642** | **0.004** | 0.072 |
| 3.00 | 0.655 | 0.512 | 100.0% | 2.22 | 2,654 | **0.508** | **0.034** | 0.410 | 0.093 | 0.163 |
| 3.50 | 0.628 | 0.514 | 99.4% | 1.81 | 1,028 | **0.582** | **0.013** | 0.390 | 0.110 | 0.282 |
| 4.00 | 0.610 | 0.519 | 94.6% | 1.41 | 413 | 0.420 | 0.128 | 0.313 | 0.232 | 0.458 |

All 530 windows yielded fits through 3.50 SD; 515 yielded fits at 4.00 SD. The 40 Hz columns select the largest absolute Spearman correlation among mean(Dur10_15_20), Dur20 and Post; the 120 Hz columns select between Post–mean(Dur10_15_20) and Post–Dur20. The sham column gives the largest absolute correlation among the three 40 Hz features.

##### S1.5 Bandwise estimates and sampling diagnostics

Table S4 reports recording diagnostics pooled across all five conditions, alongside separate MEQ correlation summaries for the 40-Hz and 120-Hz conditions. All bands showed persistence relative to interval-permuted controls. Between-band exponent magnitudes are not interpreted because filtering and event counts differ.

**Table S4.** *Pooled bandwise recording diagnostics and condition-specific MEQ correlation summaries.*

**A)** Medians over 530 windows pooled across all five conditions (4, 10, 40 and 120 Hz and sham) and PRE, DURING and POST, with interval-permuted controls.

| Band | Median $h$ | Permuted | Range, decades | Intervals per window |
| --- | --- | --- | --- | --- |
| Delta, 0.5-4 Hz | 0.618 | 0.516 | 1.79 | 982 |
| Theta, 4-8 Hz | 0.643 | 0.512 | 2.25 | 2,835 |
| Alpha, 8-13 Hz | 0.612 | 0.511 | 2.23 | 2,733 |
| Beta, 13-30 Hz | 0.667 | 0.509 | 2.55 | 5,651 |
| Low gamma, 30-48 Hz | 0.727 | 0.508 | 2.72 | 8,415 |
| High gamma, 48-70 Hz | 0.762 | 0.507 | 2.88 | 12,232 |
| Broadband, main text | 0.669 | 0.510 | 2.42 | 4,193 |

**B)** The first two numerical columns summarize the same pooled windows. The last two give the largest absolute Spearman correlation with MEQ across six trajectory features, calculated separately within 40 Hz and 120 Hz. Feature-specific alpha estimates, including signs and $p$ and $q$ values, are in Table S5. Sampling and fit diagnostics are not direct estimates of feature reliability.

| Band | Fit $R^2$ | SD of $h$ | max $\Vert\rho\Vert$, 40 Hz | max $\Vert\rho\Vert$, 120 Hz |
| --- | --- | --- | --- | --- |
| Delta | 0.990 | 0.060 | 0.394 | 0.415 |
| Theta | 0.994 | 0.045 | 0.221 | 0.228 |
| Alpha | 0.993 | 0.049 | 0.643 | 0.620 |
| Beta | 0.996 | 0.042 | 0.382 | 0.445 |
| Low gamma | 0.993 | 0.053 | 0.122 | 0.423 |
| High gamma | 0.985 | 0.066 | 0.107 | 0.181 |

Theta and alpha had similar interval counts, scaling ranges and fit quality despite different MEQ correlation estimates. Gamma bands were better sampled but had smaller 40-Hz correlations. These comparisons do not establish spectral specificity or isolate all between-band confounds. Pooled variability of $h$ is distinct from between-participant variability of a PRE-referenced trajectory feature.

**Band-specific active-versus-sham comparisons.** Of four nominal contrasts across 96 cells, three were in the 120-Hz alpha band at Dur10, Dur15 and Dur20 ($p = 0.013$, 0.013 and 0.028). All four DURING alpha contrasts were negative; at Dur20 the estimate was –0.048, with negative participant contrasts in 11 of 16. The remaining nominal cell was delta at 4 Hz Dur15 (+0.062, $p = 0.028$). These active-versus-sham contrasts and the alpha–MEQ correlations reuse active-arm Hurst estimates, so their agreement in direction is not independent confirmation.

##### S1.6 Alpha-band associations

Table S5 reports all six alpha features for both highlighted conditions. Correction is within each condition and metric; it does not cover the search across bands or conditions. No alpha-band sham rank correlation was nominal; the largest absolute estimate was 0.233.

**Table S5.** *Alpha-band MEQ associations at 40 and 120 Hz.* All estimates use $n = 18$ participants per condition. Feature definitions, metric-specific corrections and the use of bold follow Table S2.

**40 Hz**

| Feature | Pearson $r$ | $p$ | $q$ | Spearman $\rho$ | $p$ | $q$ |
| --- | ---: | ---: | ---: | ---: | ---: | ---: |
| Dur5 | 0.228 | 0.361 | 0.499 | 0.113 | 0.653 | 0.653 |
| Late mean | 0.421 | 0.083 | 0.198 | 0.369 | 0.136 | 0.204 |
| Dur20 | 0.142 | 0.567 | 0.567 | 0.110 | 0.652 | 0.653 |
| Post | **0.599** | **0.008** | 0.050 | **0.643** | **0.004** | **0.026** |
| Post–Dur20 | 0.400 | 0.099 | 0.198 | **0.498** | **0.038** | 0.114 |
| Post–late mean | 0.204 | 0.416 | 0.499 | 0.413 | 0.091 | 0.183 |

**120 Hz**

| Feature | Pearson $r$ | $p$ | $q$ | Spearman $\rho$ | $p$ | $q$ |
| --- | ---: | ---: | ---: | ---: | ---: | ---: |
| Dur5 | -0.053 | 0.836 | 0.836 | 0.051 | 0.843 | 0.843 |
| Late mean | **-0.521** | **0.029** | 0.082 | **-0.523** | **0.031** | 0.061 |
| Dur20 | **-0.608** | **0.008** | **0.049** | **-0.620** | **0.008** | 0.051 |
| Post | -0.160 | 0.524 | 0.629 | -0.124 | 0.617 | 0.740 |
| Post–Dur20 | **0.489** | **0.041** | 0.082 | **0.553** | **0.020** | 0.061 |
| Post–late mean | 0.292 | 0.242 | 0.364 | 0.361 | 0.146 | 0.219 |

The full-search interpretation is addressed below.

##### S1.7 The full landscape and a test of its structure

For the 210 reference-threshold correlations in Figure S1, the structural test applies one rank-correlation cutoff per sample size to every permutation draw. It counts 13 nominal cells, the same number as the individual permutation $p$ values.

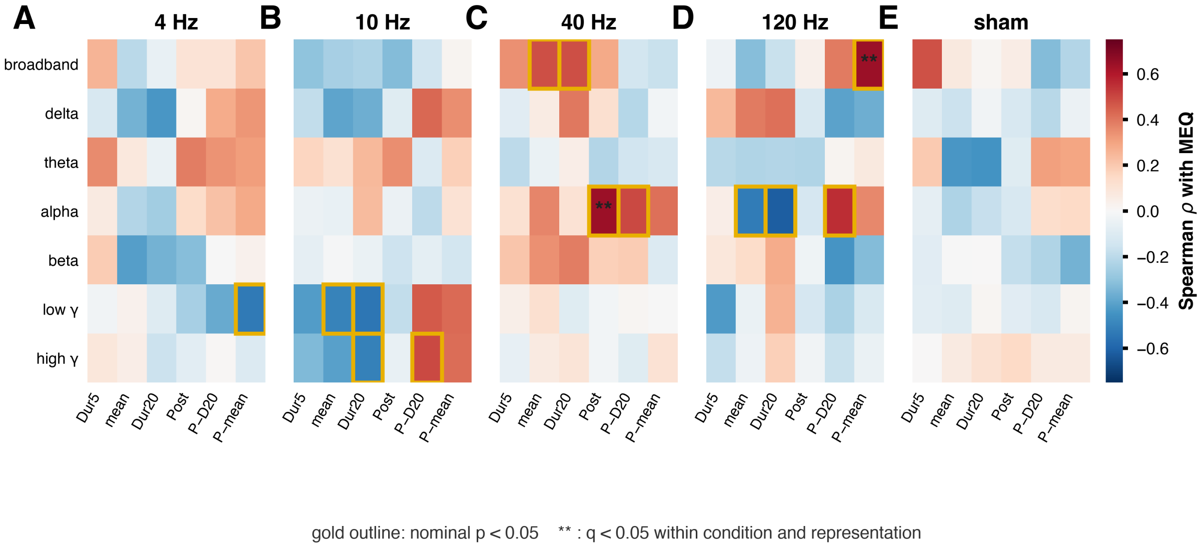



**Figure S1.** *The whole correlation landscape.* Rank correlations between MEQ total score and each of the six trajectory features, in the broadband series and each of the six bands, one panel per condition. Gold outlines mark nominal cells and a double asterisk marks a cell meeting the Benjamini-Hochberg threshold within its condition and representation. All 210 correlations in the reference-threshold search appear here. **A)** 4 Hz. **B)** 10 Hz, negative in the two gamma bands. **C)** 40 Hz, warm across the stimulation features. **D)** 120 Hz, negative during stimulation and positive for the late-to-post features. **E)** Sham, which contains no nominal cell.

Whether this distribution is more structured than chance was tested by permuting questionnaire scores within each condition, 10,000 draws. Permuting the scores leaves every dependency on the EEG side untouched, which matters because the cells are not independent: Post–Dur20 is determined by Post and Dur20, the broadband series contains every band, and adjacent bands share filter skirts. Those dependencies leave the expected count at 10.5, since expectation is additive whatever the correlations, but they widen its spread, so no binomial argument is available (Table S6).

**Table S6.** *Permutation $p$ values for four structural statistics of the landscape, per condition.* A dash marks an observed coherent block size of zero; only 120 Hz had a coherent block, of three cells. Bold marks an unadjusted $p < 0.05$.

| Condition | $p$, nominal count | $p$, empty | $p$, largest block | $p$, coherent block |
| --- | ---: | ---: | ---: | ---: |
| 4 Hz | 0.73 | 0.27 | 0.73 | – |
| 10 Hz | 0.19 | 0.26 | 0.38 | – |
| 40 Hz | 0.19 | 0.23 | 0.35 | – |
| 120 Hz | 0.20 | 0.25 | 0.13 | **0.041** |
| Sham | 1.00 | 0.25 | 1.00 | – |

The nominal count and the largest block fell within the permutation distribution in every condition. An empty sham row occurred in about a quarter of null draws, so it gives no evidence of condition specificity. At 120 Hz, a three-cell alpha block with a sign reversal between stimulation and the late-to-post change occurred in 4.1% of within-condition score permutations (unadjusted $p = 0.041$). This result was selected from multiple structural statistics and conditions, so the block remains exploratory.

### S2. Neuronal avalanches

#### S2.1 Detection-threshold and separation-time dependence

Figure S2 shows fitted distributions in one window across all six detection thresholds and the 8–48 ms separation times; main Figure 6 summarizes the full 8–256 ms sweep. At 24 ms, 204 of 530 sweep windows (38.5%) had $\tau_T < 1$, rising to 51.9% at 32 ms, 98.9% at 96 ms and 100% at 128 ms; the proportion was 99.6% at 256 ms. These sweep fits exclude potentially truncated clusters near cuts, unlike the primary fits used for main Figure 7, which give 204 of the same 530 windows (38.5%) with a duration exponent below one. The two fitting procedures agree here, so near-cut clusters do not drive this diagnostic. A finite-support fit with $\tau_T < 1$ remains defined, but cannot support the intended positive scaling relation when $\tau_S > 1$.

Positive-lag sensor timing implied delays of 1.2 ms between nearest neighbors and 8.1 ms across the array; these do not identify neural propagation speed. Median window-level mean pooled intervals were 41 ms before and 69 ms after merging coincidences. These values contextualize the 24 ms reference rather than determine it. At one mean inter-event interval, the median separation time was 69 ms and the duration exponent was below one in 96.8% of windows; the data-scaled rule did not resolve the fitting-range trade-off.

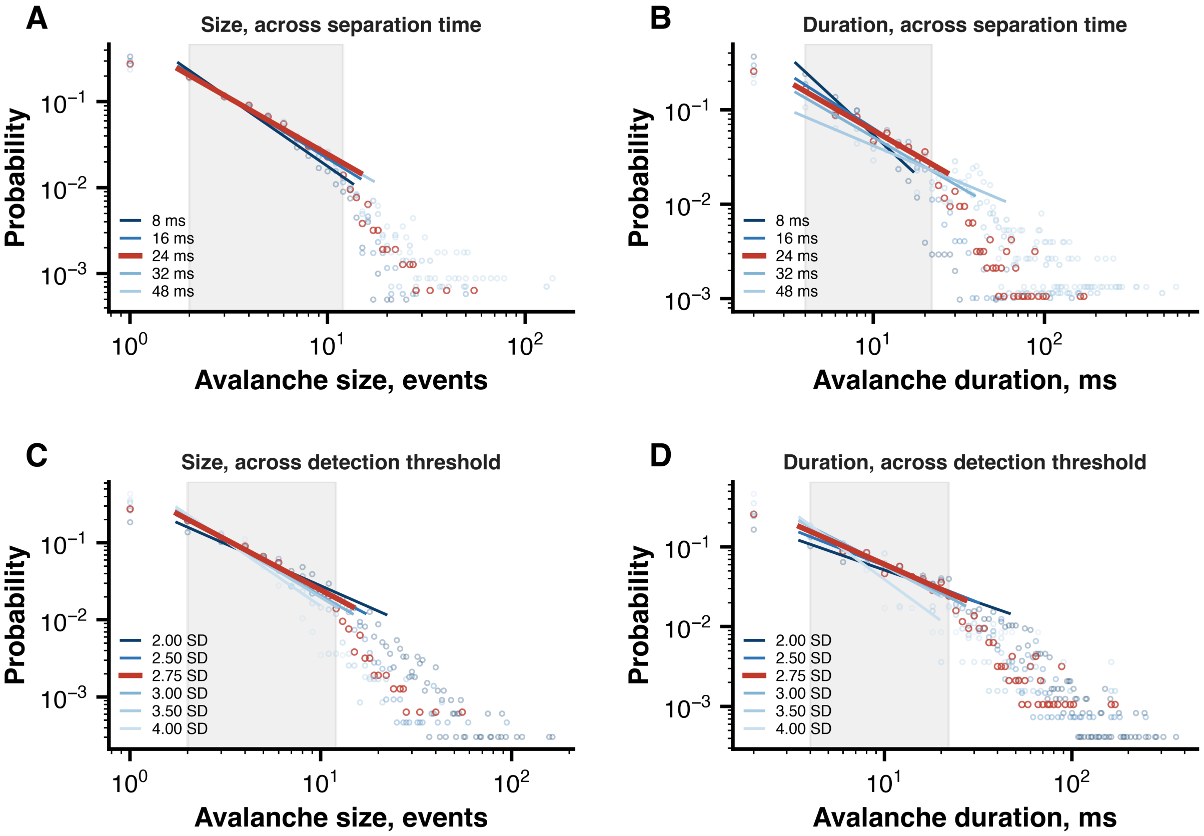



**Figure S2.** *Avalanche size and duration distributions.* **A, B)** Separation-time sweep, showing 8 to 48 ms of the 8 to 256 ms range. **C, D)** Detection-threshold sweep, all six thresholds from 2.00 to 4.00 SD.

#### S2.2 Model comparison

The fitted support in Figure S3 is shorter than the observed tail, limiting what the candidate-model comparison can resolve in that window.

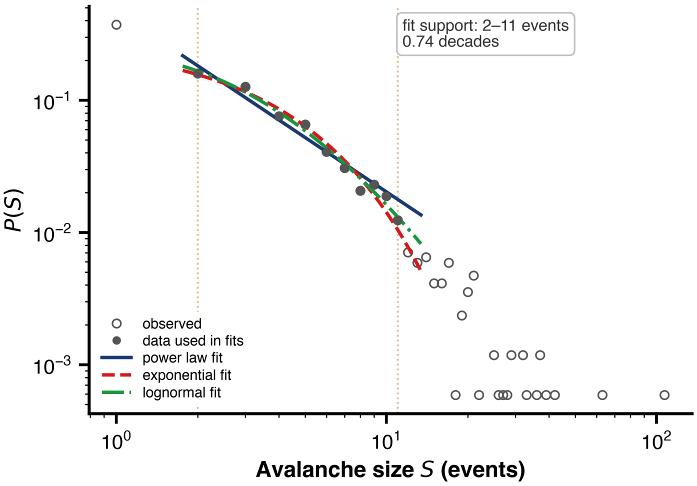



**Figure S3.** *Avalanche size distribution and finite-range model fits in the representative Dur20 window at 2.75 SD and 24 ms.* Filled points within the dotted bounds (2–11 events; 0.74 decades) entered the fits; open points were excluded. Lines extend slightly beyond the fitted support for visibility.

#### S2.3 Avalanche session trends and sham-controlled contrasts

Size-exponent medians were 1.254, 1.260, 1.317, 1.308, 1.309 and 1.206 from PRE through POST; duration-exponent medians were 1.088, 1.037, 1.043, 1.083, 1.077 and 1.031. Duration slopes were +0.011 per window in active sessions ($p = 0.154$) and +0.017 in sham sessions ($p = 0.204$). The size exponent increased within both active (+0.023 per window, $p = 0.011$) and sham (+0.040, $p = 0.015$) sessions.

Measured size–duration slope contrasts were +0.035, +0.023, +0.034 and +0.051 at 40 Hz, and +0.033, +0.052, +0.053 and +0.072 at 10 Hz from Dur5 to Dur20. The 10-Hz Dur20 comparison had $p = 0.052$. The largest within-stimulation slope contrast was measured $\gamma$ at 4 Hz (+0.015 per window, $p = 0.019$, Holm-adjusted $p = 0.077$).

Table S7 lists the four nominal window contrasts; its correction columns distinguish within-measure from all-64 results.

**Table S7.** *Four of 64 sham-controlled avalanche contrasts had nominal $p < 0.05$.* Measured $\gamma$ is the slope of log mean size against log duration; Bold marks a $q$ below 0.05 within its measure; the 4 Hz Dur10 value is 0.0498 before rounding. $q$ values are Holm-adjusted within each measure (16 cells) and across all 64.

| Measure | Condition | Window | $n$ | Contrast | 95% CI | $p$ | $q$, measure | $q$, all 64 |
|---|---|---|---|---|---|---|---|---|
| Measured $\gamma$ | 40 Hz | Dur20 | 16 | 0.051 | 0.008 to 0.094 | 0.040 | 0.646 | 1.000 |
| Size exponent | 10 Hz | Dur5 | 16 | 0.072 | 0.025 to 0.118 | 0.011 | 0.163 | 0.683 |
| Size exponent | 4 Hz | Dur10 | 15 | 0.115 | 0.057 to 0.171 | 0.003 | **0.050** | 0.199 |
| Mean size | 10 Hz | Dur5 | 16 | -0.446 | -0.840 to -0.050 | 0.049 | 0.777 | 1.000 |

Across 32 phase contrasts for the four avalanche measures, seven met an exploratory half-

SD equivalence margin: three for the measured size–duration slope, two each for the duration exponent and mean size, and none for the size exponent. The smallest margins containing their 90% bootstrap intervals ranged from 0.40 to 1.21 participant-contrast SDs, using the procedure in Section S1.2.

##### S2.4 Cross-channel alignment and spatial controls

Permuting channel intervals, circularly shifting events and redrawing event times uniformly increased median avalanche counts from 1,610 to 3,883–4,018 per window and raised the fitted size exponent from 1.28 to about 2.4–2.5. Table S8 gives the circular-shift model adequacy and rankings; its high duration rejection rates show why a best-ranked model is not necessarily an adequate one.

**Table S8.** *Circular-shift model adequacy and ranking. Entries are percentage rejected / percentage ranked best by AICc.*

| Distribution | Power law | Exponential | Lognormal |
| --- | ---: | ---: | ---: |
| Size | 81.5 / 9.5 | 14.0 / 78.7 | 14.0 / 11.8 |
| Duration | 99.8 / 0.0 | 99.4 / 0.4 | 94.7 / 99.6 |

The distance distribution of coincident events and the size-ratio change after spatial merging are shown together in Figure S4.

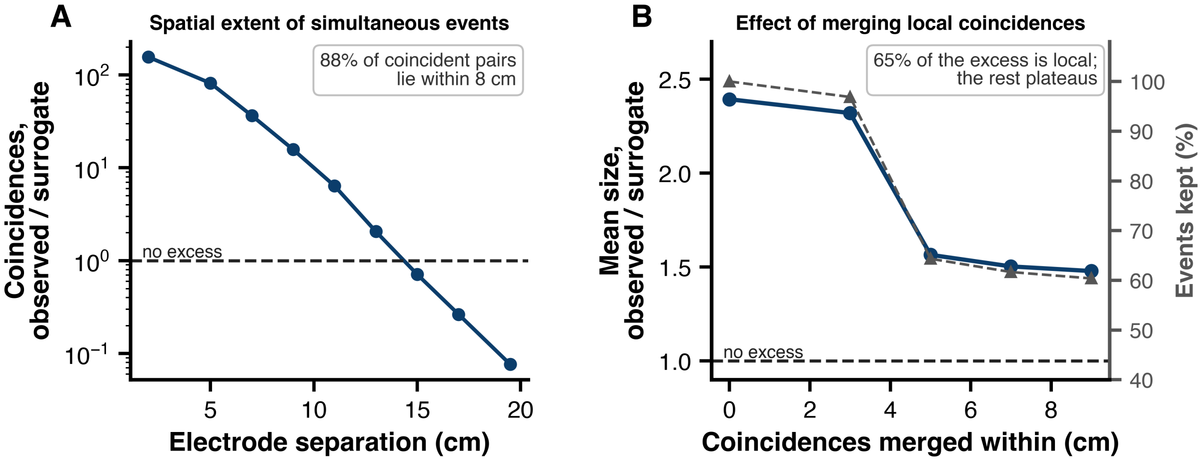



**Figure S4.** *Spatial controls.* **A)** Coincidence excess by electrode separation. **B)** Observed-to-surrogate mean-size ratio after merging nearby coincidences; triangles show retained events and dashed lines mark equality.

At 24 ms, the median observed-to-surrogate duration ratio was 0.96, exceeding the surrogate in 45.3% of windows. At 8 ms, the median duration ratio was 4.24 and exceeded the surrogate in all 530 windows, while the size ratio was 2.75 compared with 2.39 at 24 ms. These are medians of paired window ratios. Duration comparisons were therefore especially sensitive to the clustering interval.

#### S2.5 Avalanche shape collapse

Because power laws were usually rejected for avalanche size and duration, shape collapse is reported as a diagnostic only and cannot by itself indicate critical scaling in these data.

At $\gamma = 1$, where amplitude is independent of duration, the observed error was only 2% above its minimum at 1.03. The circular-shift minimum error was three times higher than observed, despite a nearly identical fitted exponent (Figure S5, Table S9).

Profile endpoints were 3.4 times the mean interior activity for observed events and 7.1 times for shifted events. The clustering rule places an event at each endpoint. After excluding endpoints, interior activity remained nearly flat at 0.45–0.51 events per sample across duration bins. The shortest profiles (10–13 samples) were interpolated to 20 points, which smooths their shape.

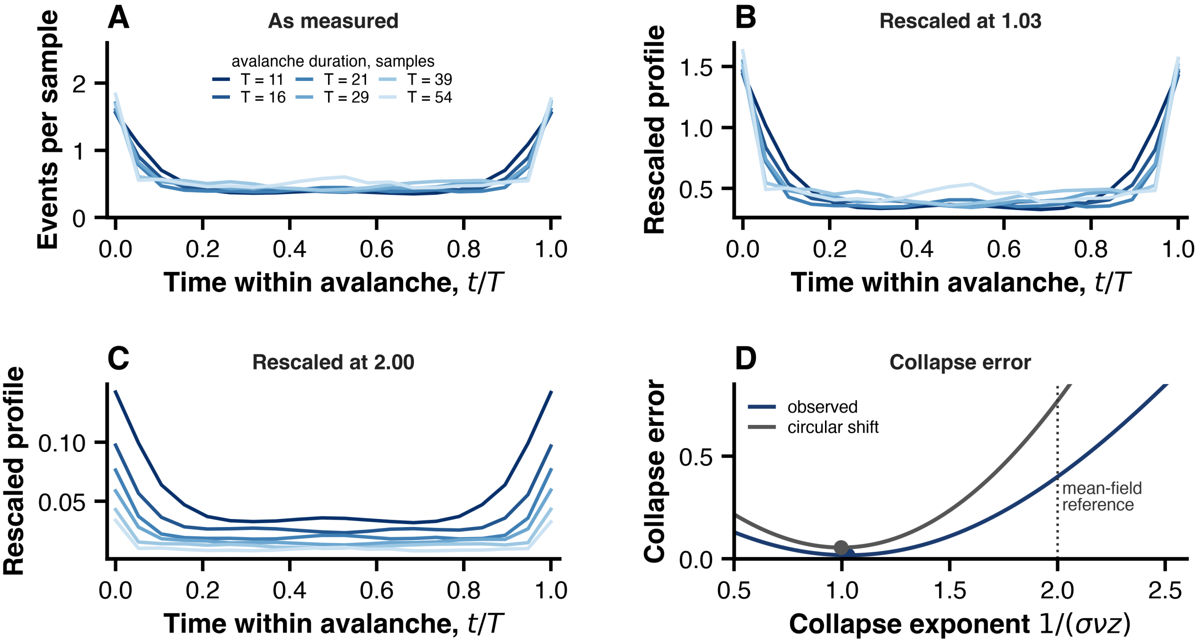



**Figure S5.** *Avalanche shape collapse.* **A)** Events per sample against normalized time for six duration bins. **B, C)** Profiles rescaled at the fitted exponent, 1.03, and the mean-field reference, 2. **D)** Collapse error for observed and circular-shift profiles; markers show minima and the dotted line marks 2.

**Table S9.** *Avalanche shape-collapse diagnostics for the observed profiles and circular-shift surrogate.* Span is the duration range in decades; Error is evaluated at the fitted exponent, Error at 2 at the mean-field reference, and Ratio is the latter divided by the former.

| Series | Avalanches | Bins | Span | Exponent | Error | Error at 2 | Ratio |
| --- | ---: | ---: | ---: | ---: | ---: | ---: | ---: |
| Observed | 127,534 | 6 | 0.69 | 1.03 | 0.0175 | 0.399 | 22.8 |
| Surrogate | 408,328 | 6 | 0.69 | 1.00 | 0.0548 | 0.767 | 14.0 |
